# Sex-Robust Lexical Markers of Aphasia: Equivalence, Reliability, and Implications for Clinical Norms and Automated Assessment

**DOI:** 10.64898/2026.12.15.774355

**Authors:** M. Zakaria Kurdi, Amir Kelson

**Author notes:** **Correspondence** concerning this article should be addressed to M. Zakaria Kurdi.

## Abstract

**Purpose:** Lexical measures of connected speech are compared with norms and used in classifiers, but clinical and reference samples often differ in sex composition. We asked which measures depend on sex and which can be interpreted against pooled norms.

**Method:** AphasiaBank transcripts from 831 speakers (385 controls, 60.3% women; 446 people with aphasia [PWA], 38.3% women) yielded 68 lexical measures. Equivalence tests classified adjusted sex differences; interactions with aphasia were retested after adjustment for aphasia type. We estimated reliability, corrected equivalence for measurement error, derived sex-referenced norms, tested classifiers trained on imbalanced data, and validated results in 143 healthy older adults from another corpus.

**Results:** Sex differences affected 19 measures in controls and 18 in PWA, mainly word-class, connective, and readability measures. A small female lexical-diversity advantage in PWA was not significant after aphasia-type adjustment. Of nine measures with moderate-to-large aphasia effects and sex equivalence, two (Über index, adjective ratio) remained equivalent after reliability correction and replicated in direction in the independent sample (18 of 19). Adding sex did not improve accuracy but, after imbalanced training, missed 20% of women with aphasia versus 4% of men; normalizing to same-sex controls kept error gaps below 2 percentage points.

**Conclusions:** Sex sensitivity of lexical measures is measure-specific and mostly small, consistent with substantial behavioral overlap in connected-speech production. Few measures suit pooled norms; for others, we provide sex-referenced norms evaluated in an independent sample of healthy older adults. Automated tools should normalize measures rather than use sex as a predictor.

---

Connected-speech analysis is now central to aphasia assessment. It captures deficits that standardized batteries miss (Fromm et al., 2017) and lexical-retrieval problems that aphasia quotients only partly reflect (Alyahya et al., 2020). Shared resources such as AphasiaBank (Forbes et al., 2012; MacWhinney et al., 2011) and efforts to standardize discourse assessment (Bryant et al., 2016; Stark et al., 2021) have made quantitative lexical analysis routine. Clinicians compare a client’s lexical diversity, word-class balance, or word frequency against normative data, and automated systems use dozens of such measures to classify aphasia or detect neurodegenerative language change (Fraser et al., 2016; Kurdi, 2024; Le et al., 2018).

Every such comparison assumes that a measure means the same thing for the client as for the reference sample. Age effects on lexical production are well documented (Burke & Shafto, 2004; Dalton & Richardson, 2015; Richardson & Dalton, 2016), but speaker sex has received little attention, and it matters clinically for two reasons. First, if a measure differs between neurologically healthy women and men, a pooled norm will misestimate impairment for whichever sex is underrepresented in it. Second, aphasia and control samples often differ in sex composition. In AphasiaBank, as in many clinical cohorts, people with aphasia (PWA) are mostly men and controls mostly women, so group differences, and the features a classifier learns, may partly encode sex, as shown for imbalanced training data in medical imaging (Larrazabal et al., 2020).

## Neural Foundations and Sex

Word production in connected speech draws on distributed, mostly left-hemisphere networks. A ventral stream maps sound onto meaning, and a dorsal stream links sound to articulation (Hickok & Poeppel, 2007). The semantic system is organized around an anterior temporal hub (Binder et al., 2009; Lambon Ralph et al., 2017). Because these components can be damaged separately, aphasia profiles reflect injury to dissociable parts of the system (Fridriksson et al., 2018), and lexical measures differ in which component they tax: word-class and function-word indices depend more on grammatical encoding, and diversity, sophistication, specificity, and semantic-association measures more on lexical-semantic retrieval (Mätzig et al., 2009; Saffran et al., 1989). This mapping is interpretive, but it has direct support: in post-stroke aphasia, damage to the inferior fronto-occipital fasciculus predicts less varied vocabulary (Wilmskoetter et al., 2019).

Three proposals locate sex differences in this system, and they have fared differently. The bilateral account, that women represent language less asymmetrically, has not held up: language is strongly left-lateralized in both sexes (Frost et al., 1999; Sommer et al., 2004), asymmetry differences are small in very large samples (Kong et al., 2018), and most brains combine female- and male-typical features (Eliot et al., 2021; Joel et al., 2015). A connectivity account instead holds that the network’s location is shared but its wiring differs; connectivity alone can classify a speaker’s sex well above chance (Xu et al., 2020), with converging developmental and processing evidence (Burman et al., 2008; Wirth et al., 2007). A declarative/procedural account holds that women rely more on declarative memory for lexical retrieval (Ullman, 2004; Ullman et al., 2008), consistent with a small female advantage in verbal fluency and memory (Hirnstein et al., 2023) and with children’s morphological patterns (Hartshorne & Ullman, 2006). Behavioral differences in verbal ability are small (Hyde, 2005), but differences in word use are consistent and motivate a fourth, similarity account, on which sex differences in aphasic speech are largely the ordinary population differences carried over: women use more verbs and pronouns, and men more articles, prepositions, and long words (Mulac et al., 2001; Newman et al., 2008).

These accounts describe intact brains, yet aphasia follows injury, and if wiring differs by sex the same lesion could yield different lexical profiles in women and men. The older claim that women are less impaired and recover better rested on small clinical series (Basso et al., 1982; McGlone, 1977; Pizzamiglio et al., 1985) and was not borne out by registries (Engelter et al., 2006; Hier et al., 1994); higher aphasia rates in women are largely explained by their older age at stroke (Li et al., 2024; Wallentin, 2018). Recent lesion work reports sex-specific lesion patterns (Bonkhoff et al., 2021), with sex-specific associations between white-matter damage and language outcomes, including differences in the contributions of left-hemisphere language and domain-general pathways (Kernbach et al., 2023).

For connected speech, the accounts make distinct predictions. A bilateral (reserve) account predicts no sex difference in controls but a female advantage that emerges in aphasia. A connectivity account predicts small differences in controls, because intact networks reach similar output by different routes, but pathway-specific differences in aphasia. A declarative/procedural account predicts a female advantage in retrieval-dependent measures, such as lexical diversity, in both controls and PWA. A similarity account predicts small, word-class-specific differences that mirror ordinary word use, with no change in aphasia beyond what sample composition produces. This same distributed signal bears on assessment. If many measures each differ a little, a classifier trained on sex-imbalanced data may learn sex as a shortcut (Larrazabal et al., 2020). And a sex-dependent measure calls for sex-referenced normative modeling (Marquand et al., 2016) rather than a pooled reference.

## Measurement Questions

Four points shape how sex sensitivity should be studied. A nonsignificant difference is not evidence of a negligible one; that requires an equivalence test (Lakens et al., 2018). A difference significant in one group but not another does not show that the groups differ; that requires an interaction test (Gelman & Stern, 2006; Nieuwenhuis et al., 2011). When women and men are unevenly distributed across aphasia types, a pooled difference can reflect phenotype composition (Kertesz & Sheppard, 1981). And measurement error shrinks group differences toward zero (Spearman, 1904), so an unreliable measure can appear equivalent simply because it is noisy.

## The Present Study

Using AphasiaBank, we mapped sex sensitivity across 68 lexical measures. We asked: (a) which lexical measures differ between women and men, and which are demonstrably equivalent, in neurologically healthy controls; (b) which measures differ between women and men, and which are equivalent, in people with aphasia (PWA); (c) whether sex-related differences in lexical measures emerge, disappear, or change in aphasia after accounting for aphasia type; (d) which measures are sensitive to aphasia but robust to sex, after accounting for reliability; (e) for which measures pooled norms are sufficient and for which sex-referenced norms are needed; and (f) how the handling of sex affects classifiers trained on imbalanced data. We validated the sex effects, norms, and marker reliability in an independent sample of healthy older adults. We expected differences in controls to be small and concentrated in word-class and style measures, and tested whether a lexical-diversity difference emerges in aphasia, as the connectivity and bilateral accounts predict, or disappears once aphasia type is modeled, as the similarity account predicts.

## Method

### Design and Data

This study is a secondary analysis of the AphasiaBank data set (MacWhinney et al., 2011), which contains English-language discourse samples transcribed in CHAT format (MacWhinney, 2000). All collection sites of this data set follow a standardized protocol comprising a personal narrative, picture descriptions, a story retelling, and a procedural description. Only participants’ speech was analyzed. Data were collected by the contributing sites under their own institutional review board approvals, with informed consent from all participants.

The sex variable refers to the binary sex field recorded in the CHAT header of AphasiaBank transcripts. Because this field may not distinguish biological sex from gender identity, sex should be read here as recorded sex; reporting follows the SAGER guidelines (Heidari et al., 2016). The study was not preregistered; all analytical thresholds were specified in the analysis code, which generated the reported tables.

### Participants

We retained one transcript per speaker to avoid treating repeated recordings as independent observations. Speakers were identified by site and speaker codes in the filenames, and exact duplicates were removed. For speakers with multiple recordings, we retained the earliest session; diagnostic classification was based on that session. Speakers classified as not aphasic according to the Western Aphasia Battery–Revised (WAB-R; Kertesz, 2007), or with missing sex or age, were excluded (Figure 1). Diagnostic labels were harmonized across sites.

**Figure 1.**
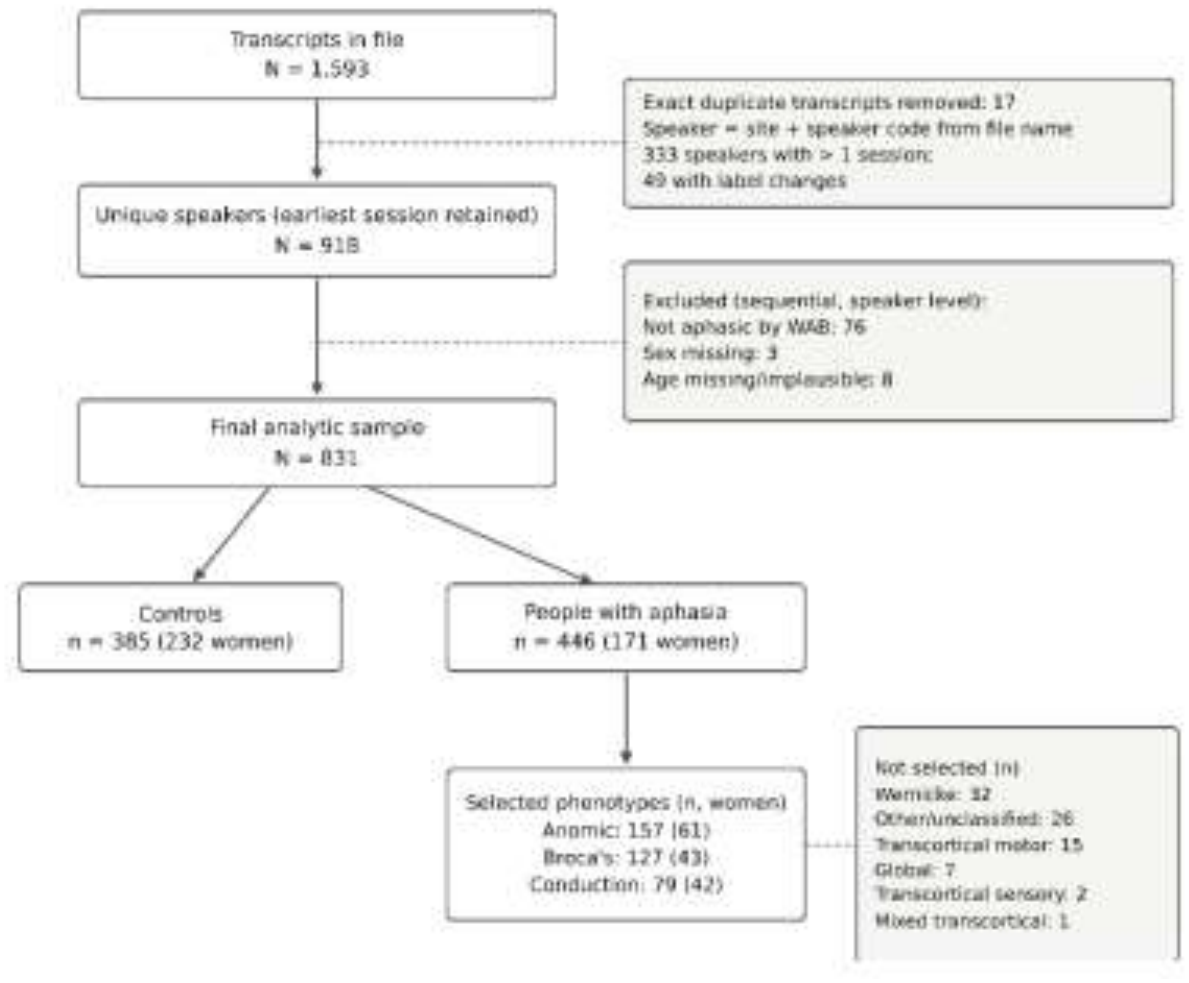
Participant flow. Of 1,593 transcripts (17 exact duplicates removed), 918 unique speakers remained after one session per speaker (the earliest) was retained; 333 speakers had more than one session. After sequential exclusions, the analytic sample comprised 831 speakers. Phenotypes analyzed separately required at least 30 speakers including at least 10 women and 10 men; all people with aphasia (PWA) contributed to the pooled analyses. WAB = Western Aphasia Battery.

Aphasia-type analyses included only WAB subtypes with at least 30 speakers, including at least 10 women and 10 men. All eligible PWA were included in pooled analyses. WAB Aphasia Quotients were available for only a subset of PWA and were therefore used descriptively rather than as covariates.

### Lexical Measures

CHAT codes, retracings, and fillers were removed before processing the transcripts with spaCy and NLTK/WordNet (Bird et al., 2009; Honnibal et al., 2020; Miller, 1995) to isolate lexical properties from disfluency and markup artifacts. To verify that this preprocessing did not bias sex comparisons, we report Glasgow Norms coverage and sensitivity checks against uncleaned token denominators.

The initial inventory comprised 95 lexical features drawn from the authors’ previous work on text complexity and automated language-based disease detection (Kurdi, 2019, 2020, 2024) and nine ratings from the Glasgow Norms (Scott et al., 2019). Because the features characterize lexical properties and do not require syntactic parsing, readability measures were retained only when based primarily on lexical properties; sentence length was calculated over CHAT utterances. Features requiring unavailable resources, including the MRC database (Coltheart, 1981), were excluded.

The final set comprised 68 features across seven domains (Table 1): (1) lexical density and word-class balance; (2) lexical diversity (e.g., MATTR, MTLD, HD-D); (3) semantic association (WordNet and embedding similarity); (4) lexical sophistication (e.g., word frequency); (5) specificity (WordNet monosemy and hyponymy); (6) psycholinguistic ratings; and (7) connectives, sentiment, and readability. Given feature intercorrelations, we also estimated the effective number of independent tests (31.0; Li & Ji, 2005), which indicates that false-discovery-rate correction across the full 68 tests is conservative. We removed exact monotonic duplicates (|ρ| ≥ .999) across speakers, retaining a single canonical metric from each algebraically equivalent family (e.g., retaining Guiraud’s index over the corrected type–token ratio and the function-word index over the raw function-word ratio).

**Table 1.** Lexical Features Analyzed, by Domain (68 Features After Redundancy Reduction)

| Domain | k | Features |
|---|---|---|
| Lexical density | 10 | Lexical density 1 and 2 (LD1, LD2); function-word index (WFI); adjective, noun, verb, preposition, and adverb ratios; noun–verb ratio; adjective–noun ratio |
| Lexical diversity | 22 | Number of different words; type–token ratio (TTR); Guiraud’s index; MATTR (10-word window and max[10, N/10]); MTLD; HD-D; Herdan’s C; Brunet’s W; Über index; Yule’s K; Sichel’s S; Maas index; Honoré’s R (two variants); Shannon entropy; TTR and Guiraud’s index over bigrams, trigrams, and four-grams |
| Semantic association | 9 | WordNet Wu–Palmer, path, and Leacock–Chodorow similarity; mean cosine similarity in GloVe (50, 100, 200, 300 dimensions) and word2vec (300 dimensions); pointwise mutual information |
| Lexical sophistication | 5 | Proportion of rare content words; mean word frequency (Zipf); hapax legomena ratio; general all-purpose verbs; irregular-verb ratio |
| Lexical specificity | 3 | Monosemous-word ratio; WordNet senses per word; hyponym ratio |
| Psycholinguistic | 9 | Glasgow Norms familiarity, concreteness, imageability, and age of acquisition (nouns); arousal, valence, dominance, semantic size, and gender association (content words) |
| Connectives, sentiment, readability | 10 | Connectives per word and per utterance; argumentative connectives per word and per utterance; TextBlob, VADER, and SentiWordNet polarity; Gunning Fog; Spache; Dale–Chall |

*Note.* k = number of features. MATTR = moving-average type–token ratio; MTLD = measure of textual lexical diversity; HD-D = hypergeometric distribution index.

### Statistical Analysis

The analysis comprised five steps: (1) estimating sex differences; (2) testing whether these differences changed with aphasia; (3) identifying sex-robust aphasia markers and assessing reliability; (4) deriving clinical norms; and (5) evaluating sex-related differences in automated classification. Key findings were subsequently examined in an independent corpus (Figure 2).

**Figure 2.**
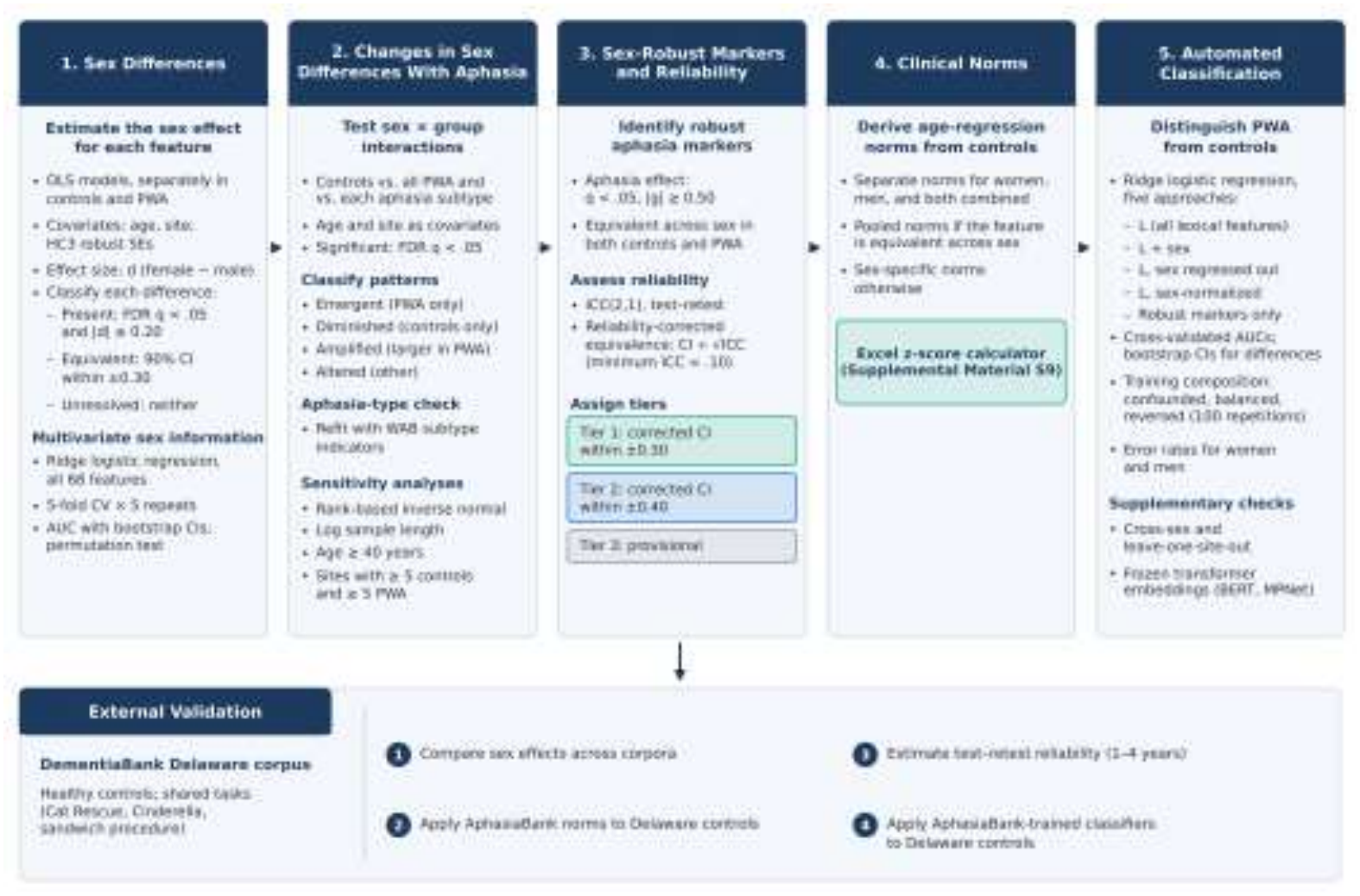
Schematic overview of the analytical pipeline. The analysis comprised five sequential steps. (1) Sex differences: Feature-level differences between women and men. (2) Aphasia-related interactions: Sex × diagnostic group interactions were examined to determine whether sex differences were emergent, diminished, amplified, or altered in people with aphasia (PWA). (3) Sex-robust markers and reliability: Features with substantial aphasia effects and evidence of equivalence between sex groups in both controls and PWA were identified. Test–retest reliability was assessed using intraclass correlation coefficients (ICC), with reliability-adjusted equivalence analyses used to classify markers into three tiers. (4) Clinical norms: Age-regression norms were derived from healthy controls. (5) Automated classification: Ridge logistic regression models were evaluated using alternative feature representations and sex-adjustment strategies, including lexical features, sex-related predictors, robust markers, and transformer-based embeddings. Finally, a validation test was performed using the Delaware Corpus.

#### Step 1: Sex Differences

For each feature, we fitted separate ordinary least squares (OLS) models in controls and PWA, with sex as the predictor of interest and age and site as covariates. HC3 robust standard errors accounted for heteroscedasticity (Long & Ervin, 2000). Effect sizes (***d***) were calculated as adjusted female minus male differences divided by the pooled within-group standard deviation, with positive values indicating higher scores in women. Group differences were classified into three categories: present when the false-discovery rate ***q*** < **.05** (Benjamini & Hochberg, 1995) and |***d***| ≥ **0.20**; equivalent when the **90**% confidence interval fell entirely within ±**0.30** bounds based on two one-sided tests (Lakens et al., 2018; Schuirmann, 1987); and unresolved otherwise. A sensitivity analysis that added a quadratic age term to the control models left every feature’s sex-difference classification unchanged and shifted the standardized sex coefficients by at most 0.03 *SD*, indicating that the sex effects reported here are not artifacts of nonlinear age trends. The equivalence analysis was repeated using margins of ±0.20 and ±0.40. The primary margin lies between Cohen’s (1988) small (0.20) and medium (0.50) benchmarks.

We also assessed multivariate sex information using ridge logistic regression across all 68 features (le Cessie & van Houwelingen, 1992). Performance was evaluated using fivefold stratified cross-validation repeated five times. Age and sample length were removed within each training fold to prevent information leakage (Kaufman et al., 2012). Confidence intervals were estimated by bootstrap and significance by permutation testing (Ojala & Garriga, 2010). Because controls and PWA differed in sample size, AUC was also calculated at equal sample size in both groups. At the domain level, composite scores were derived from the first principal component of control-standardized features (Jolliffe & Cadima, 2016). Sample length was covaried in the decoding and sensitivity analyses to test whether effects reflected the amount of speech rather than its composition; the primary feature-level models omitted it so that each estimate reflects the total sex difference.

#### Step 2: Changes in Sex Differences Associated With Aphasia

We tested whether sex differences changed with aphasia using sex × diagnostic group interactions, rather than comparing significance levels across groups. Models included age and site and compared controls with all PWA and individual aphasia subtypes. Interactions were considered significant at FDR-adjusted *q* < .05. Significant interactions were classified as emergent (difference in PWA only), diminished (difference in controls only), amplified (same direction, larger in PWA), or altered (other patterns). Classifications involving any q value between .025 and .10 were flagged as borderline; nonsignificant interactions were interpreted descriptively. Because sex distributions varied across aphasia subtypes, significant interactions were refitted with WAB subtype indicators. Robustness was assessed through four sensitivity analyses: (1) rank-based inverse normal transformation (Beasley et al., 2009); (2) adjustment for log sample length; (3) restriction to speakers aged 40 years or older; and (4) restriction to the eight sites with at least five controls and five PWA. An interaction was considered robust if it retained significance and direction in the first two analyses and its direction and at least 50% of its original effect size in the latter two. Aphasia severity was not modeled because it was available for few PWA and was undefined for controls.

#### Step 3: Sex-Robust Markers and Reliability

A sex-robust marker was defined as a feature with a substantial aphasia effect (FDR-adjusted *q* < .05, |*g*| ≥ 0.50) and equivalence across sex groups in both controls and PWA.

Test–retest reliability was estimated using ICC(2,1) for speakers with at least two sessions (Koo & Li, 2016; Shrout & Fleiss, 1979). Because session intervals were unknown and some PWA may have received treatment, these estimates may reflect both measurement variability and genuine longitudinal change.

To assess the potential influence of measurement error on equivalence, we conducted a reliability-adjusted analysis. Each group’s 90% CI was divided by the square root of its ICC, using a minimum ICC of .10 (Spearman, 1904), and equivalence was retested. Markers were classified into three tiers: Tier 1, corrected CI within ±0.30; Tier 2, corrected CI within ±0.40 but not ±0.30; and Tier 3, provisional markers meeting neither criterion. These tiers are an operational classification derived from the present data, not established clinical standards. We also propagated the bootstrap uncertainty in each group’s ICC into this classification by resampling the ICC within its interval and retabulating the tiers. This plug-in disattenuation scales both the point estimate and the interval half-width by 1/√ICC, moving the estimate away from zero; because it treats the sample ICC as fixed, it is a sensitivity check rather than an exact confidence interval for a disattenuated effect.

#### Step 4: Clinical Norms

Age-regression norms were derived from controls for each feature, separately for women, men, and the combined sample. Pooled norms were recommended for features equivalent across sex groups and sex-specific norms otherwise. Norms and an Excel-based z-score calculator are provided in Supplemental Material S9.

#### Step 5: Automated Classification

Ridge logistic regression classifiers were trained to distinguish PWA from controls. Features were standardized and age-residualized using training data only. Five approaches were compared:

L: All lexical features.
L + sex: Lexical features with sex added as a predictor.
L, sex regressed out: Lexical features adjusted for sex.
L, sex-normalized: Features expressed relative to the mean of same-sex controls and divided by the pooled control SD. This normalization used the unadjusted same-sex control mean and SD; the age-conditioned norms (Supplemental Material S9) are provided separately for settings in which residual age effects matter.

Robust markers: Sex-robust markers only.

Performance was evaluated through cross-validated AUCs, with speaker-bootstrap CIs for paired differences. We also examined the effect of training-set composition under three conditions: confounded (90% women among controls and 90% men among PWA), balanced (equal proportions in both groups), and reversed (90% men among controls and 90% women among PWA). Training samples were equal in size, and all models were evaluated on the same held-out speakers across 100 repetitions. Error rates were calculated separately for women and men.

Supplementary analyses assessed cross-sex generalizability at equal training sizes, cross-site generalizability using leave-one-site-out prediction, and feature contributions using exact Shapley additive explanations for a linear model (Lundberg & Lee, 2017).

To examine dependence on hand-crafted features, we repeated the relevant analyses using frozen BERT (Devlin et al., 2019) and MPNet-based sentence embeddings (Reimers & Gurevych, 2019; Song et al., 2020), separately and combined with lexical features. Sex information was also decoded from each representation separately within controls and PWA.

### External Validation in Healthy Controls

We examined generalizability using healthy controls from the DementiaBank Delaware corpus (Lanzi et al., 2023), an independently collected data set of older adults recorded using a partly overlapping protocol. Some participants had repeat recordings 1–4 years later. Analyses were restricted to three tasks administered comparably in both corpora: Cat Rescue, Cinderella, and the sandwich procedure. Because task markers were absent and task order varied across AphasiaBank sites, sessions were segmented automatically using task-specific vocabulary and Viterbi decoding with a penalty for switching tasks. Utterances lacking task-specific vocabulary and located far from other utterances assigned to the same task were discarded. Task boundaries were manually checked in a random sample of 10 sessions (60 boundaries: the start and end of each of the three tasks). Boundaries fell within one utterance of the hand-identified location in 63% of cases and within two utterances in 77% (median displacement one utterance). Exact agreement was lower because task transitions in connected speech are intrinsically gradient: speakers move from one task to the next through disfluencies, false starts, fillers, and exchanges with the examiner, so the precise boundary utterance often falls in a gray area and is a matter of judgment even for a human rater. Consistent with this, an independent large-language-model rater applying the same coding rules agreed with 65% of the manual judgments and reproduced the median displacement of one utterance, with the remaining discrepancies almost all at task onsets and involving such low-content filler or examiner speech. This model-based agreement is a secondary check and does not substitute for human inter-rater reliability. Because lexical features are pooled over the whole task and computed as ratios or means over many tokens, a shift of this size moves only about 1–2% of a task’s text and is therefore expected to have a negligible effect on the measures.

The primary speaker-selection criteria were applied to the shared-task data. Participants were required to contribute at least 10 words per task for controls and at least 50 words across the three tasks for PWA. Features were recomputed using the same processing pipeline in both corpora. Four analyses were conducted: (1) comparison of sex effects across corpora; (2) application of AphasiaBank-derived norms to Delaware controls; (3) estimation of test–retest reliability over the 1–4-year interval; and (4) application of AphasiaBank-trained classifiers to Delaware controls to assess generalizability to an independent healthy population.

## Results

### Sample

The 831 speakers came from 27 sites (Table 2). Women made up 60.3% of controls but only 38.3% of people with aphasia. This imbalance was large, χ²(1) = 39.75, *p* < .001. On average, PWA were slightly older than controls (Welch *t* = 3.70, *p* < .001, *g* = 0.27). Although significant, this gap was small; the medians were close (61.2 vs. 62.5 years), and controls had a wider age range (SD 20.2 vs. 12.2 years). Control women were younger than control men (55.0 vs. 60.2 years), so every model adjusted for age. PWA also produced shorter samples than controls (*d* = −0.59 on log-transformed token counts, 95% CI [−0.79, −0.40]). Among PWA, women produced somewhat longer samples than men (*d* = 0.23 [0.06, 0.39]).

**Table 2.** Participant Characteristics by Group and Phenotype.

| Group | N | Women, n (%) | Age, *M* (*SD*) | Age range | Age W / M | Tokens, *M* (*SD*) | WAB-AQ, *M* (*SD*) [n] | MDE d |
|---|---|---|---|---|---|---|---|---|
| Controls | 385 | 232 (60.3) | 57.1 (20.2) | 18–90 | 55.0 / 60.2 | 2,296 (1,519) | — | 0.29 |
| All PWA | 446 | 171 (38.3) | 61.5 (12.2) | 26–91 | 60.5 / 62.1 | 1,239 (1,123) | 66.3 (20.9) [57] | 0.27 |
| Anomic | 157 | 61 (38.9) | 61.5 (11.6) | 33–86 | 59.5 / 62.8 | 1,606 (1,237) | 83.2 (5.7) [24] | 0.46 |
| Broca’s | 127 | 43 (33.9) | 59.4 (12.4) | 26–85 | 57.6 / 60.3 | 575 (517) | 52.4 (16.4) [20] | 0.53 |
| Conduction | 79 | 42 (53.2) | 62.4 (13.4) | 31–91 | 62.1 / 62.7 | 1,667 (1,196) | 67.9 (10.1) [5] | 0.63 |

*Note.* PWA = people with aphasia; W / *M* = mean age of women / men; tokens = word tokens per sample; WAB-AQ = Western Aphasia Battery Aphasia Quotient (available for a subset; n in brackets); MDE = minimum detectable female–male difference at 80% power, two-sided α = .05. Controls came from 10 sites and PWA from 26. Three subtypes (anomic, Broca’s, conduction; *n* = 363) were analyzed separately; the remaining 83 PWA fell outside these groups and contributed only to the pooled analyses.

Three phenotypes were large enough to analyze on their own: anomic (*n* = 157), Broca’s (*n* = 127), and conduction aphasia (*n* = 79). The proportion of women ranged from 33.9% in Broca’s to 53.2% in conduction, χ²(2) = 7.77, *p* = .021. Power was adequate for the pooled groups but limited within phenotypes. The minimum detectable difference was *d* = 0.29 in controls and 0.27 in PWA, but 0.46–0.63 within phenotypes. Severity could be checked in only the 57 PWA with a WAB-AQ; there, women and men were similar (68.1 vs. 65.1; *g* = 0.14 [−0.39, 0.67]), too small a subsample to establish whether severity differs by sex in the broader repository. Aphasia itself affected the measures strongly, as expected: PWA differed from controls on 52 of 68 features (*q* < .05). The largest effects were for the preposition ratio, the Gunning Fog index, and Guiraud’s index (g ≈ −2.0; Supplemental Table S1).

### Sex Effects

Sex differences were modest and balanced. In controls, 19 of 68 features showed a difference (10 higher in women, 9 in men). In PWA, 18 did (15 and 3). Many features were statistically equivalent across sex: 34 in controls and 36 in PWA, with 16 equivalent in both groups at once. The remaining features were unresolved (15 in controls, 14 in PWA; Table 3; Figure 3; Supplemental Table S2). The differences that did appear were spread across the lexicon. In controls, women used more connectives (per word, *d* = 0.59), a higher function-word index (0.49), more verbs (0.36), and more familiar words (0.44). Men scored higher on Dale–Chall reading difficulty (−0.76), the noun–verb ratio (−0.52), the preposition ratio (−0.48), and the noun ratio (−0.35). Men also used words rated as more masculine (−0.36; higher scores indicate more masculine-rated words) and had slightly higher Herdan’s C (−0.23). Seven of these features also showed a sex difference in people with aphasia, including women’s higher connective rate, function-word index, and verb ratio, and men’s higher Dale–Chall score, noun–verb ratio, and masculine word rating (−0.39; Table 3). At the domain level, controls differed most in lexical density (*d* = 0.61) and in connectives, sentiment, and readability (0.53). They did not differ at all in lexical diversity or semantic association (−0.04 for both; Supplemental Table S8; Supplemental Figure S1).

**Figure 3.**
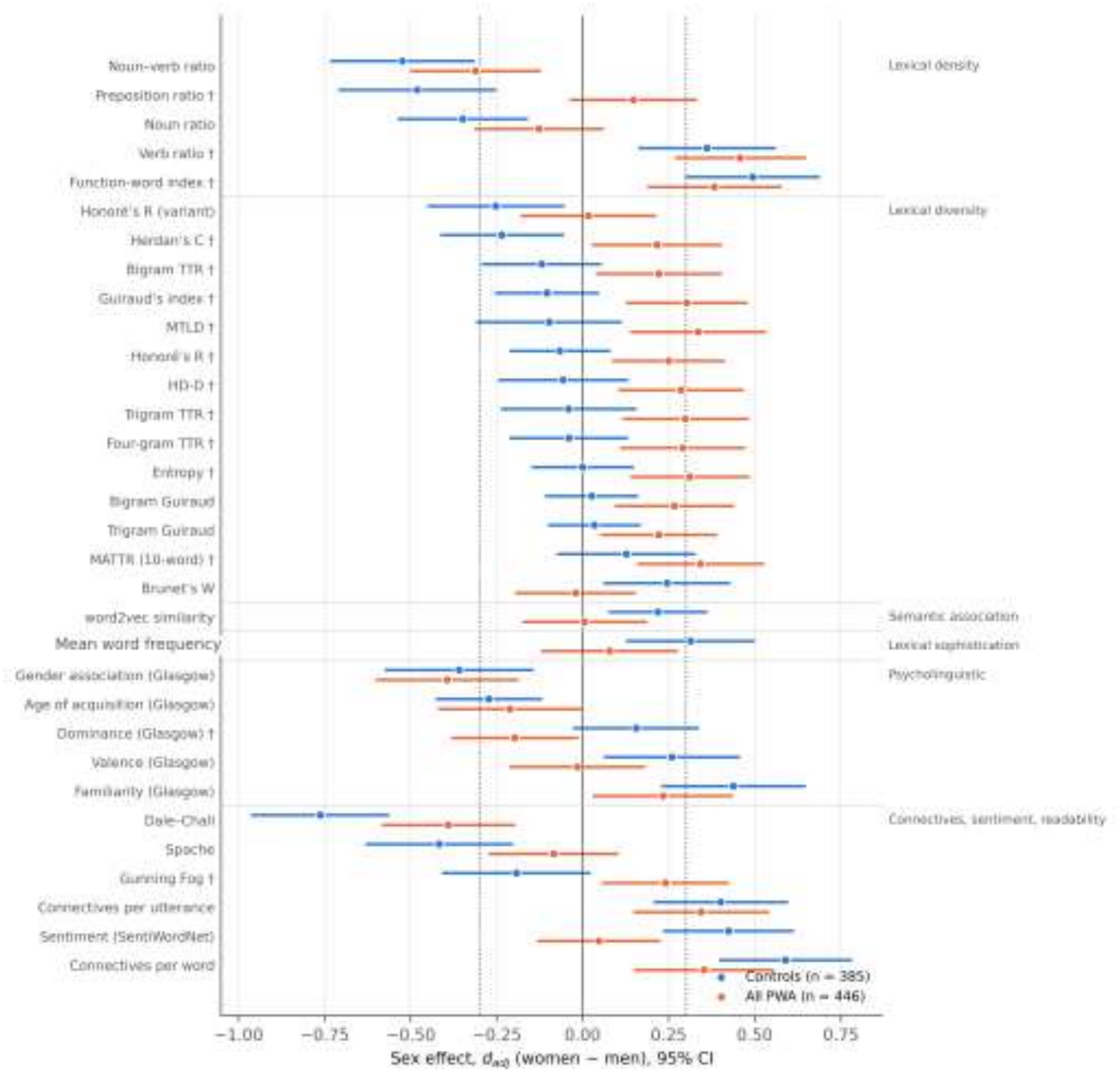
Sex effects in controls and in people with aphasia. Age- and site-adjusted female − male differences (d, 95% CI) in controls (circles; *n* = 385) and all people with aphasia (PWA; squares; *n* = 446) for the 32 features with a sex difference in either group or a significant sex × aphasia interaction (†). The shaded band marks the equivalence margin (±0.30). Differences were present for 19 features in controls (10 higher in women, 9 higher in men) and 18 in PWA (15 and 3). MATTR = moving-average type–token ratio; HD-D = hypergeometric distribution index; TTR = type–token ratio.

**Table 3.** Sex Effects on 68 Lexical Features, by Group.

| Group | Present, W > M | Present, *M* > W | Unresolved | Equiv. ±0.20 | Equiv. ±0.30 | Equiv. ±0.40 | Borderline |
|---|---|---|---|---|---|---|---|
| Controls | 10 | 9 | 15 | 14 | 34 | 51 | 10 |
| All PWA | 15 | 3 | 14 | 12 | 36 | 52 | 9 |
| Anomic | 0 | 0 | 68 | 0 | 0 | 15 | 0 |
| Broca’s | 0 | 0 | 66 | 0 | 2 | 16 | 0 |
| Conduction | 0 | 0 | 68 | 0 | 0 | 4 | 0 |

*Note.* Present = FDR *q* < .05 and \|d<sub>adj</sub>\| ≥ 0.20 (age- and site-adjusted); W = women, *M* = men. Unresolved = neither present nor equivalent at the primary margin (±0.30). Equiv. = 90% CI of d<sub>adj</sub> within the margin. Borderline = q between .025 and .10. FDR = false discovery rate. Equiv. ±0.20 and Equiv. ±0.40 are standalone sensitivity columns and are not mutually exclusive with Present; a feature can be both present and within the ±0.40 band.

The count of equivalent features depended on the margin used. With a ±0.20 margin, 14 features were equivalent in controls; with a ±0.40 margin, 51 were. Even so, the features together still carried some sex signal. A classifier could decode sex from all 68 features at once (AUC = .75 [.71, .81] in controls and .67 [.62, .72] in PWA; both permutation *p* = .005; Supplemental Figure S2). Decoding looked lower in aphasia, but this is uncertain, because at equal sample size the two were close (.65 vs. .62). The connectives-and-readability domain carried the most information (AUC loss of .145 when permuted).

We then asked whether aphasia changes these sex patterns. The sex × group interaction was significant for 15 features (Figure 4). Nine were emergent: mostly lexical-diversity indices, such as Guiraud’s index, MATTR, HD-D, and entropy, that showed no difference in controls but higher values in women with aphasia (*d* = 0.24–0.34). Two were diminished (the male advantage in preposition ratio and Herdan’s C), two were amplified (the female advantage in verb ratio and function words), and two were altered (Supplemental Table S3). All 15 were small (|*d*| = 0.32–0.43) and borderline (*q* = .026–.044), and none was robust. Fourteen lost significance after a rank-based transformation, and six after adjustment for sample length. Ten further features differed in controls only and two in PWA only, but without a significant interaction, which is not evidence of change (Gelman & Stern, 2006).

**Figure 4.**
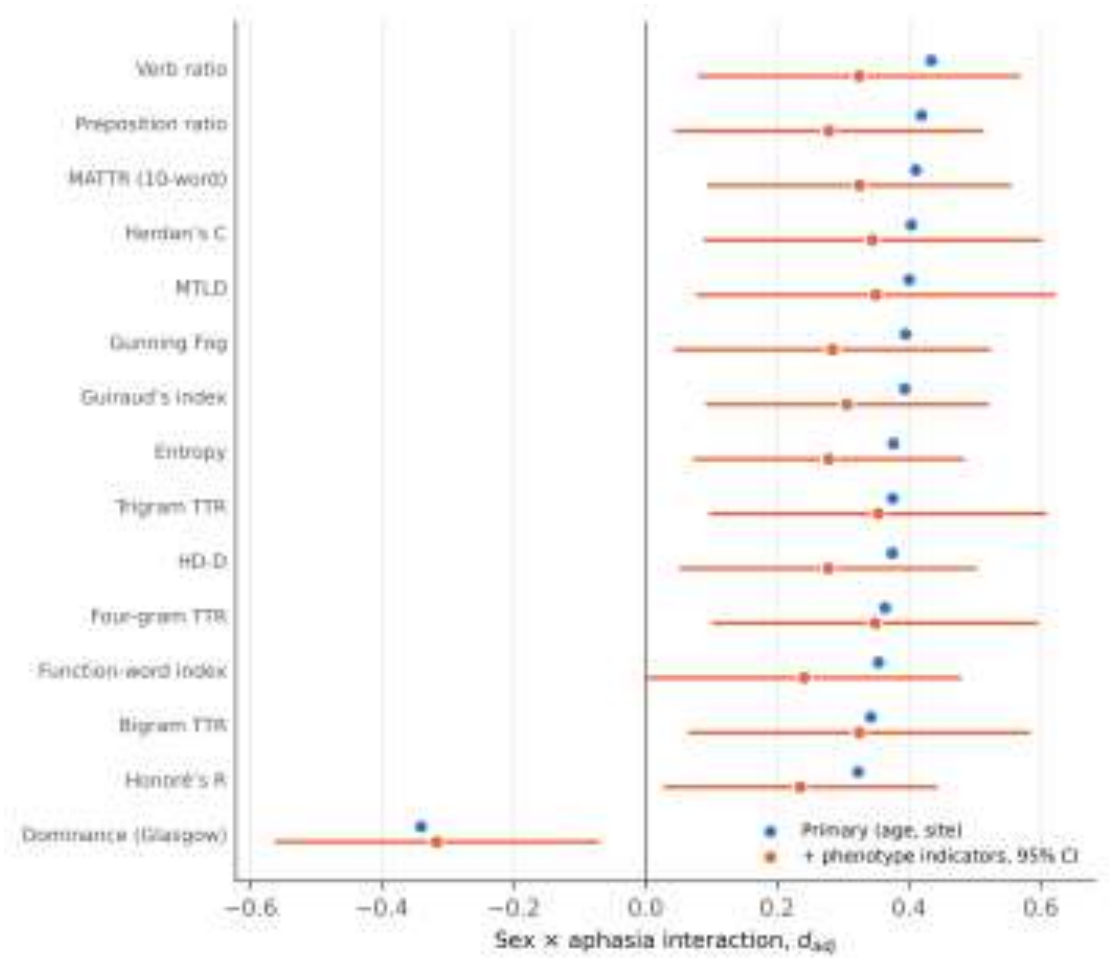
Sex × aphasia interactions before and after adjustment for aphasia type. Interaction estimates (d, 95% CI) for the 15 features with a significant interaction in the primary model (circles; adjusted for age and site) and after adding Western Aphasia Battery (WAB) subtype indicators for people with aphasia (squares; reference = anomic). Estimates kept their direction but retained only 67%–96% of their size (median 78%), and none remained significant. MATTR = moving-average type–token ratio; HD-D = hypergeometric distribution index; TTR = type–token ratio. Several subtype-adjusted intervals exclude zero at the nominal level but did not survive Benjamini–Hochberg correction across 68 tests (*q* = .09–.19). *Note.* Each panel plots a between-sex gap against a horizontal line at zero (parity); points are medians and vertical bars the 2.5th–97.5th percentiles over 50 repetitions. The **top row** shows the false-positive gap (men − women) in controls and the **bottom row** the miss-rate gap (women − men) in people with aphasia (PWA); the **three columns** are the training compositions (confounded, balanced, reversed). Within each panel the five representations (lexical, BERT, MPNet, BERT + lexical, MPNet + lexical) are shown for three sex-handling strategies: no sex input (gray circles), a sex input added (orange squares), and features normalized to same-sex controls (green diamonds).

Aphasia type offered a simpler explanation. Women and men were distributed unevenly across phenotypes, and men were overrepresented in Broca’s aphasia (66%), the phenotype with the lowest lexical diversity. Once we added WAB subtype indicators, none of the 15 interactions remained significant (*q = .09–.19*). The estimates kept their direction but shrank, retaining only 67%–96% of their size (median 78%; e.g., Guiraud’s index fell from 0.39 to 0.31). The number of sex differences within PWA then fell from 18 to 13. Within individual phenotypes, no sex difference reached significance, although power there was limited.

### Sex-Robust Markers and Reliability

We next looked for markers that track aphasia but not sex. Of the 38 features highly sensitive to aphasia, 21 also showed a sex difference and 8 were unresolved. That left 9 markers that were equivalent across sex in both groups (Figure 5): lexical density (LD1), the adjective ratio, the Über index, Wu–Palmer, path, and Leacock–Chodorow similarity, the monosemous-word and hyponym ratios, and argumentative connectives per utterance. These span five of the seven domains.

**Figure 5.**
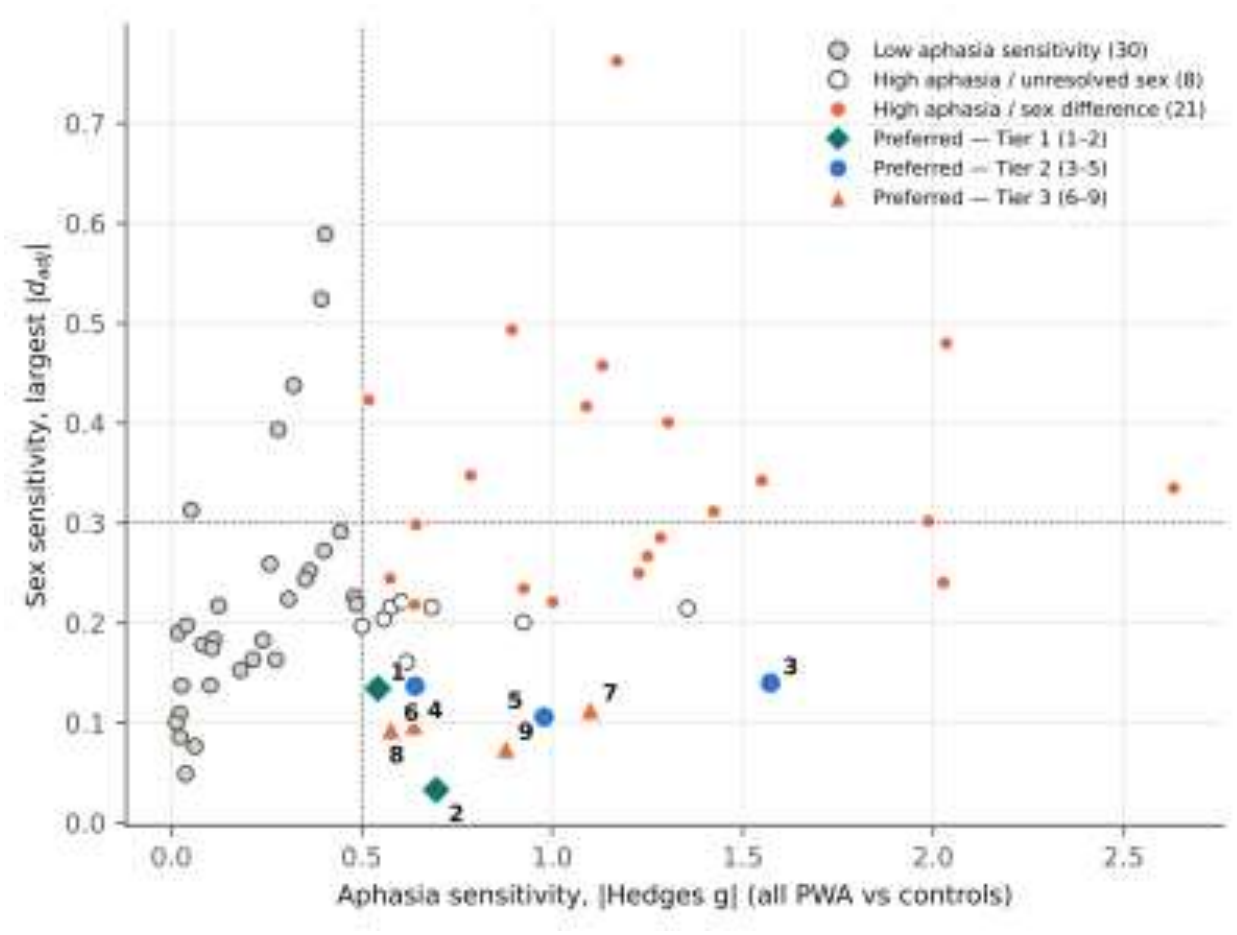
Aphasia sensitivity versus sex sensitivity. Each of the 68 features is placed by its aphasia effect (|Hedges’ g|, all people with aphasia [PWA] vs. controls) and its largest sex effect (|*d*| in controls or PWA). The shaded band marks the equivalence margin (±0.30) and the dashed line |*g*| = 0.50. Of 38 highly aphasia-sensitive features, 21 showed a sex difference, 8 were unresolved, and 9 (numbered) were equivalent across sexes in both groups. Marker shapes show the tiers defined by the reliability-corrected equivalence test in AphasiaBank (Figure 6; Table 4); in the independent Delaware sample, Wu–Palmer similarity moved to Tier 3 and the monosemous-word ratio to Tier 2 (Table 4, Figure 8). The nine markers are numbered 1 Über index and 2 adjective ratio (Tier 1, diamonds); 3 lexical density (LD1), 4 argumentative connectives per utterance, and 5 Wu–Palmer similarity (Tier 2, circles); and 6 hyponym ratio, 7 Leacock–Chodorow similarity, 8 monosemous-word ratio, and 9 path similarity (Tier 3, triangles). *Note.* Cross-validated AUC for decoding sex within **controls (blue circles; n = 385)** and within **people with aphasia (orange squares; n = 446)**, with age and log token count removed, for each representation along the x-axis (lexical, BERT, MPNet, BERT + lexical, MPNet + lexical); error bars are bootstrap 95% CIs. Higher AUC means more recoverable sex information. The dashed line marks chance (AUC = .50).

**Table 4.** Reliability and Reliability-Corrected Sex Equivalence of the Nine Sex-Robust Markers.

| Marker | \|*g*\| | ICC controls [95% CI] | ICC PWA [95% CI] | Observed 90% CI, controls | Reliability-adjusted 90% CI, controls | Observed 90% CI, PWA | Reliability-adjusted 90% CI, PWA | Tier | ICC DE [95% CI] | Tier DE |
|---|---|---|---|---|---|---|---|---|---|---|
| Über index | 0.54 | .72 [.60, .85] | .85 [.77, .90] | [−0.03, 0.22] | [−0.03, 0.26] | [0.00, 0.27] | [−0.01, 0.30] | 1 | .82 [.66, .89] | 1 |
| Adjective ratio | 0.70 | .43 [.26, .60] | .71 [.61, .80] | [−0.18, 0.16] | [−0.27, 0.24] | [−0.19, 0.12] | [−0.22, 0.15] | 1 | .57 [.42, .69] | 1 |
| Lexical density (LD1) | 1.57 | .34 [.13, .72] | .72 [.54, .86] | [−0.14, 0.19] | [−0.23, 0.33] | [−0.01, 0.29] | [−0.02, 0.35] | 2 | .29 [.04, .55] | 2 |
| Argumentative connectives/utterance | 0.64 | .65 [.53, .74] | .72 [.60, .81] | [−0.18, 0.19] | [−0.22, 0.23] | [−0.02, 0.29] | [−0.03, 0.35] | 2 | .36 [.00, .63] | 2 |
| Wu–Palmer similarity | 0.98 | .33 [.13, .68] | .56 [.20, .86] | [−0.16, 0.16] | [−0.28, 0.28] | [−0.27, 0.06] | [−0.37, 0.08] | 2 | .05 [−.28, .37] | 3 |
| Leacock–Chodorow similarity | 1.10 | .24 [.04, .61] | .56 [.21, .88] | [−0.26, 0.03] | [−0.53, 0.06] | [−0.25, 0.08] | [−0.34, 0.11] | 3 | .39 [.07, .65] | 3 |
| Path similarity | 0.88 | .16 [.01, .65] | .54 [.14, .88] | [−0.13, 0.19] | [−0.32, 0.48] | [−0.24, 0.09] | [−0.33, 0.13] | 3 | .17 [−.07, .40] | 3 |
| Hyponym ratio | 0.58 | .34 [.08, .57] | .64 [.52, .74] | [−0.07, 0.26] | [−0.13, 0.45] | [−0.11, 0.21] | [−0.13, 0.27] | 3 | .42 [.17, .56] | 3 |
| Monosemous-word ratio | 0.64 | .24 [.03, .49] | .58 [.41, .73] | [−0.08, 0.27] | [−0.16, 0.56] | [−0.20, 0.08] | [−0.26, 0.11] | 3 | .49 [.20, .67] | 2 |

*Note.* \|*g*\| = absolute Hedges’ g, all PWA versus controls. ICC = ICC(2,1) between first and second sessions (controls *n* = 111, PWA *n* = 181) with speaker-bootstrap 95% CI. *d* = age- and site-adjusted female − male difference (equivalence margin ±0.30); corrected = 90% CI divided by the square root of the group’s ICC (ICC < .10 set to .10). Tier 1 = corrected CI within ±0.30 in both groups; Tier 2 = within ±0.40; Tier 3 = provisional. ICC DE = ICC(2,1) between two sessions 1–4 years apart in 36 healthy older adults (Delaware corpus, shared tasks); Tier DE = tier recomputed with the Delaware ICC for controls.

Being sex-neutral is not sufficient, however, because a clinical marker must also be reliable. Session-to-session reliability varied widely (median ICC .53 in controls and .75 in PWA). On average, the robust markers were less reliable than the other features (median ICC .34 vs. .56 in controls, permutation *p* = .015; .64 vs. .77 in PWA, *p* = .076; Figure 6A; Supplemental Table S4). Reliability was good to moderate for the Über index (.72 in controls, .85 in PWA), argumentative connectives (.65, .72), the adjective ratio (.43, .71), and lexical density (.34, .72). It was poor in controls for the WordNet similarity measures (.16–.33).

**Figure 6.**
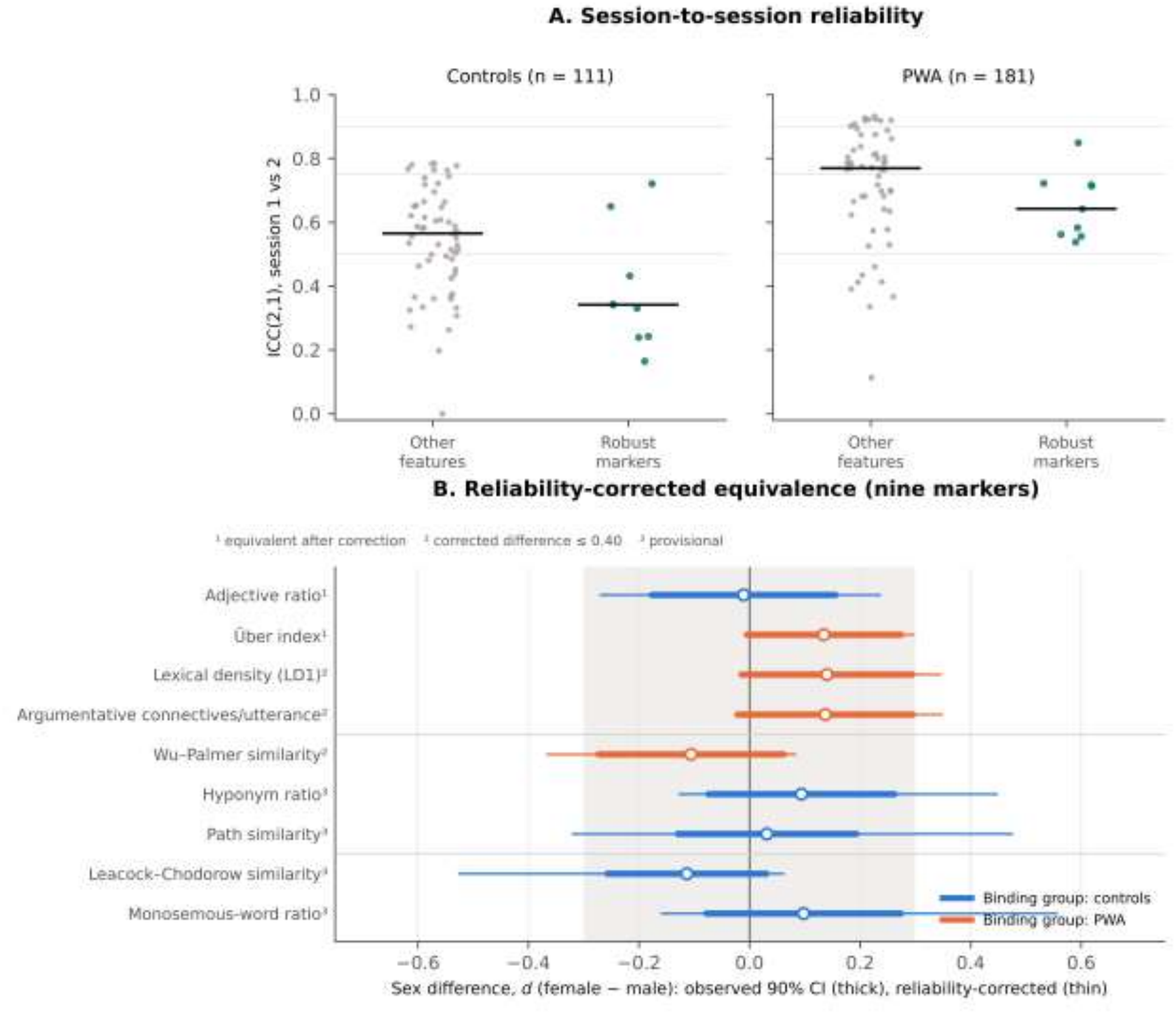
Session-to-session reliability and reliability-corrected equivalence. (A) Intraclass correlations, ICC(2,1), between the first and second sessions for the 59 other features and the nine sex-robust markers, in controls (*n* = 111) and people with aphasia (PWA; *n* = 181); horizontal lines are medians. (B) Sex differences (d, female − male) for the nine markers: observed 90% CIs (thick) and CIs corrected for reliability (thin; divided by the square root of the group’s ICC), with point estimates (open circles). The shaded band marks the equivalence margin (±0.30). Superscripts and dividers give the tiers based on AphasiaBank reliability: ¹ equivalent after correction; ² corrected difference ≤ 0.40; ³ provisional. Tiers recomputed with the Delaware reliability estimates are given in Table 4.

Low reliability can make a measure look equivalent, so we repeated the equivalence test after correcting for it. This correction sorted the markers into tiers. Two stayed clearly equivalent (Tier 1: Über index, adjective ratio). Three stayed within ±0.40 (Tier 2: lexical density, argumentative connectives, Wu–Palmer similarity). The other four were provisional (Figure 6B; Table 4). Propagating the bootstrap uncertainty in the ICC, the adjective ratio retained Tier 1 in 87% of resamples, whereas the Über index did so in only 61% (falling to Tier 2 otherwise), so its Tier 1 status should be read as provisional; the Tier 2 and Tier 3 assignments were largely stable. Finally, based on the control analyses, pooled norms were adequate for 34 features with demonstrated equivalence, and sex-specific norms were indicated for the other 34: 19 with a demonstrated sex difference, for which sex-referenced norms are warranted, and 15 unresolved, for which sex-specific norms are a precaution pending calibration rather than a demonstrated need (Supplemental Material S9). The Über index cleared the screening threshold on its unadjusted aphasia effect; its adjusted effect (*d*_adj_ = −0.27) was smaller than those of the adjective ratio and lexical density, and than several non-selected features, such as the hapax-legomenon ratio (*d*_adj_ = −0.33), so its aphasia sensitivity should be read with that in mind. Because the reliability correction divides each interval by the square root of the ICC, a very low reliability (e.g., ICC ≈ .16 for path similarity and .24 for the monosemous-word ratio) widens the interval roughly 2.0–2.5-fold and can by itself prevent equivalence from being established; a Tier 3 classification therefore reflects insufficient test–retest reliability—often from restricted variance in healthy picture descriptions—rather than positive evidence of a sex difference.

### Automated Classification

Distinguishing PWA from controls was near-ceiling. A classifier using all lexical features reached a cross-validated AUC of .991 (Table 5; Supplemental Table S5). How we handled sex barely changed this. Adding it made no difference (ΔAUC = .000 [−.001, .001]), and neither did normalization. Regressing it out (−.007 [−.012, −.003]) or using the robust markers alone (−.012 [−.019, −.006]) lowered accuracy only slightly. The pooled cross-validated metrics above reflect the cohort’s natural sex imbalance (controls 60.3% women, PWA 38.3%), in which diagnosis and sex are moderately correlated in opposite directions; the composition-shift analyses that follow instead manipulated training-set sex ratios deliberately. These results demonstrate strong discrimination in the available case-control sample, rather than established performance in screening, differential diagnosis, or detection of mild aphasia.

**Table 5.**
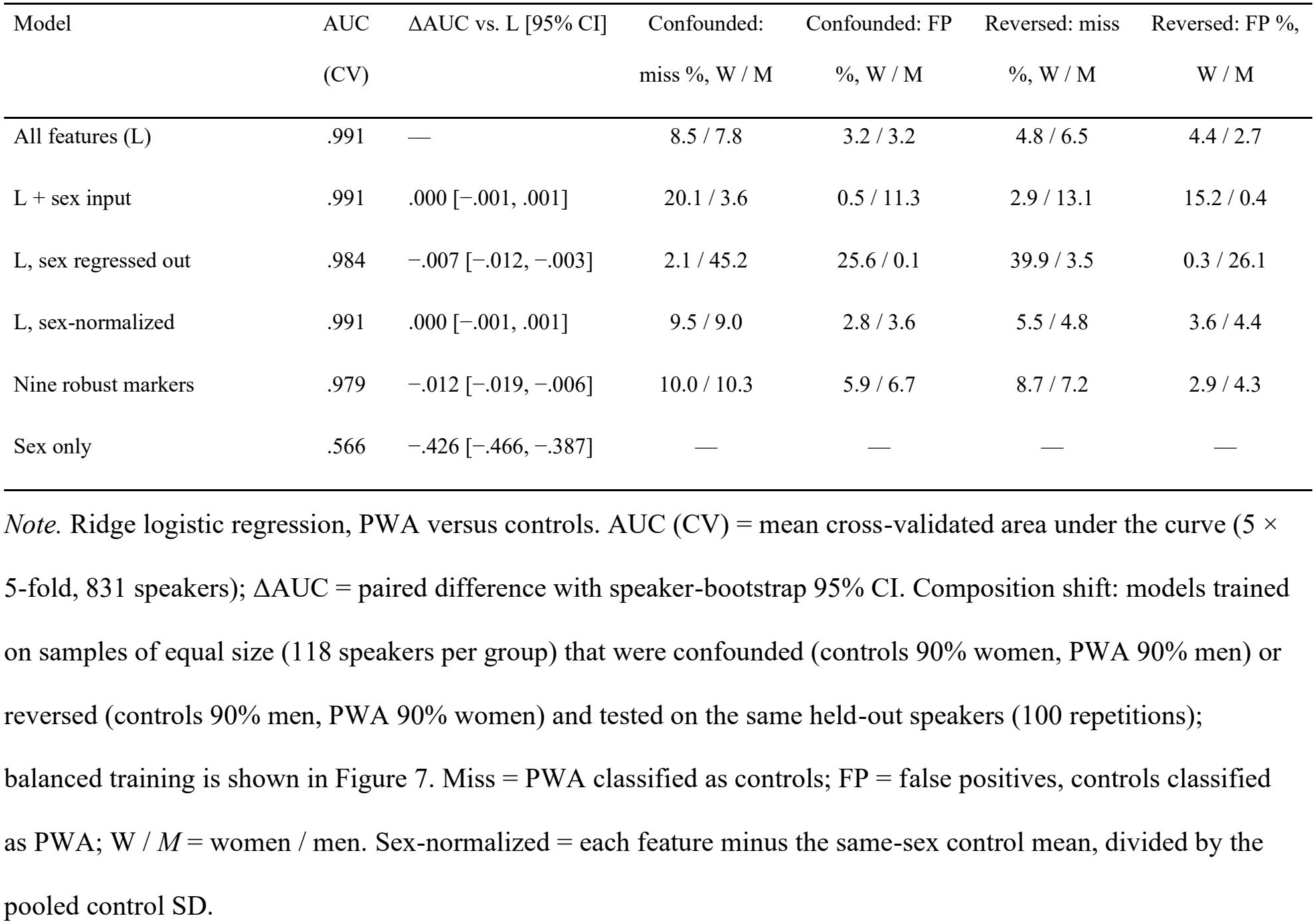
Aphasia Classification and Sex-Specific Errors by Handling of Sex.

Accuracy, however, is not the whole story. We stress-tested each model by skewing the sex mix of the training data (Figure 7). The plain classifier held up well, and the gap between women and men stayed at or below 1.9 percentage points. But once sex was an input, the classifier used it as a shortcut. After confounded training, it missed 20.1% of women with aphasia but only 3.6% of men, and it falsely flagged 11.3% of control men but only 0.5% of control women. Reversing the training reversed the pattern. Regressing sex out was no fix, because it removed aphasia information along with sex and then missed 45.2% of men. Geometrically, when sex and diagnosis are correlated in the training sample, residualizing a feature on sex also projects out part of the diagnostic axis, shifting men toward the control distribution and women toward the PWA distribution. Only normalization and the robust markers stayed stable, within 1.5 points across all designs.

**Figure 7.**
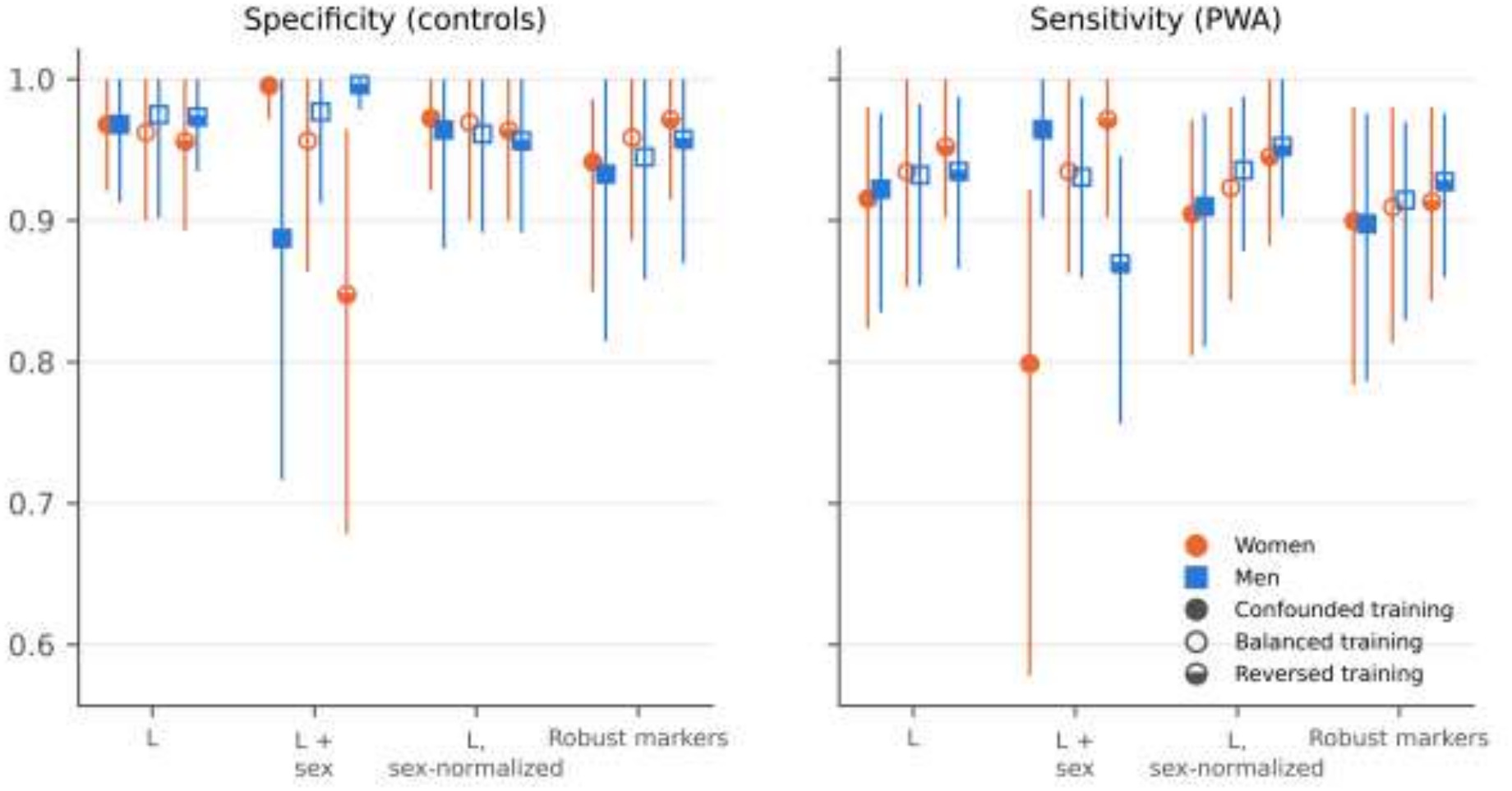
Sex-specific errors of aphasia classifiers after training on samples with different sex composition. False-positive rates in controls (left) and miss rates in people with aphasia (PWA; right) for women (circles) and men (squares), averaged over 100 repetitions. Classifiers were trained on samples of equal size that were confounded (controls 90% women, PWA 90% men), balanced (50% women), or reversed (controls 90% men, PWA 90% women) and tested on the same held-out speakers. Vertical bars show 95% intervals across repetitions; wide vertical separations between women and men indicate sex-dependent errors. (L, sex regressed out is omitted because its 45.2% miss rate in men compresses the scale; full values are in Table 5.) Adding sex as an input or regressing it out produced large, composition-dependent gaps; normalizing features to same-sex controls and using the robust markers did not.

Two further checks showed the models were otherwise sound. A model trained on one sex generalized to the other (mean AUC gap .000 [−.012, .010]), and leave-one-site-out prediction matched cross-validation (pooled AUC .991). Half of the plain classifier’s importance came from sex-sensitive features (Supplemental Figure S3). This did not cause sex-dependent errors, though, because those features’ aphasia effects were several times larger than their sex effects. A sex input, by contrast, ranked only 21st of 69 inputs. These nine markers were pre-specified from the Step 3 screening on the full sample. In a fully nested analysis that reselected markers within each training fold by the same criteria, the robust-marker classifier reached an AUC of .94 [.77, .98], modestly below the .98 obtained with the fixed set and with a wider interval that reflects selection on smaller per-fold samples. The core markers were reselected at high rates (e.g., the adjective ratio in 96% of folds and path similarity in 76%), indicating a reasonably stable selection, although the Über index was reselected in only 16% of folds, consistent with its weak adjusted aphasia effect (*d*_adj_ = −.27). Their classifier performance should therefore be read as an evaluation of a prespecified, data-derived subset rather than a strictly nested out-of-sample estimate.

The same pattern appeared with transformer embeddings. BERT and MPNet classified aphasia at least as well as the lexical features (AUC .991 and .996). They also encoded more sex information (decoding AUC in controls .86 and .82, vs. .76 for the lexical features). Yet without a sex input, no representation produced an error gap above 2.6 percentage points. And when a sex input was added, its shortcut effect was far smaller for the embeddings (≤ 3.5 points) than for the lexical features (16.0 in the inner-CV models; Supplemental Table S6, Figures S4–S5). The lexical-feature decoding AUCs reported here and in Table S6 use inner cross-validation hyperparameter tuning, whereas the Step 1 values (.75 in controls, .67 in PWA) use the fixed regularization of the primary models.

### External Validation in Healthy Controls

The Delaware sample comprised 143 healthy older adults (113 women, 30 men; ages 60–88 years), 36 of whom were recorded again 1–4 years later. We repeated the key analyses in these controls. Power was limited there (only 30 men; minimum detectable difference about *d* = 0.58). Several estimates had 95% confidence intervals excluding zero (e.g., the function-word index, 0.72 [0.26, 1.17]), but none survived false-discovery-rate correction across the 68 measures. The overall pattern nonetheless replicated in the Delaware corpus (Figure 8A; Supplemental Table S7). The sex effects correlated with those of the main analysis across all 68 features (ρ = .76), and 18 of the 19 significant differences had the same sign (sign test, *p* < .001). Many were close in size (e.g., function-word index 0.72 vs. 0.49; Dale–Chall −0.69 vs. −0.76). Only word familiarity reversed. The norms also transferred to the Delaware corpus (Figure 8B). For sex-sensitive features, sex-specific norms cut the gap between women’s and men’s mean z scores from 0.28 to 0.13 SD, and the gap in the proportion below an illustrative threshold of z = −1.5 from 4.0 to 1.4 percentage points. For equivalent features, the gap remained small and comparable as expected (0.09 vs. 0.12 SD). The reliability tiers held up over the 1–4-year interval as well. The Über index (ICC = .82) and the adjective ratio (.57) were again among the most reliable features and stayed in Tier 1. Lexical density (.29) and argumentative connectives (.36) stayed in Tier 2. Wu–Palmer similarity, however, was unreliable here (.05) and dropped to Tier 3 (Figure 8C; Table 4). Finally, the AphasiaBank-trained classifiers transferred cleanly: the primary models correctly classified at least 99% of Delaware controls, with no sex-dependent false positives. Because the Delaware cohort contained no people with aphasia, this analysis validates the healthy reference norms, control sex effects, long-term stability, and classifier specificity (false positives), not the generalization of the aphasia markers or classifiers to an independent clinical sample. The monosemous-word ratio, provisional (Tier 3) in AphasiaBank, rose to Tier 2 in Delaware (ICC = .49).

**Figure 8.**
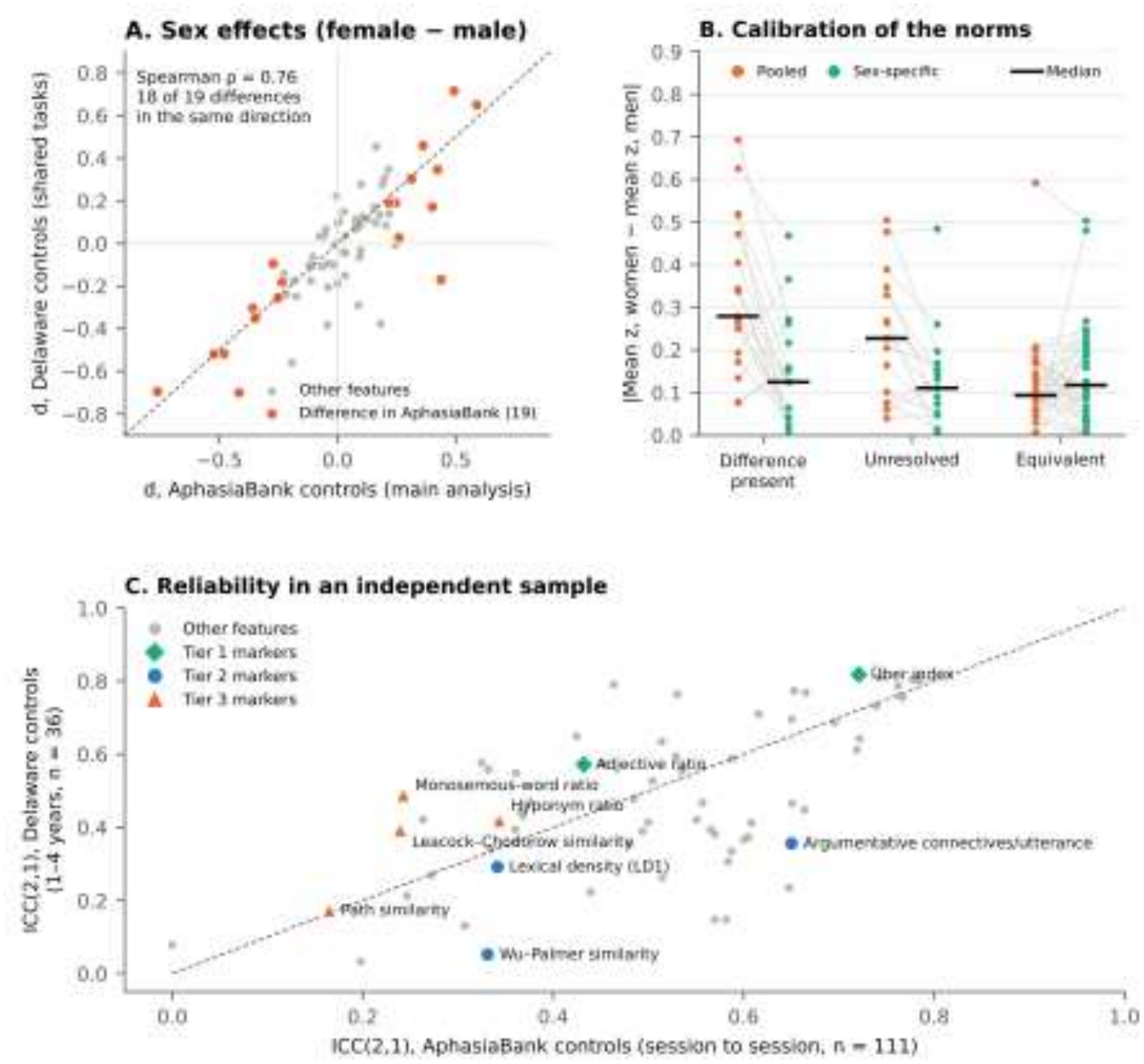
External validation in the Delaware corpus. (A) Sex differences (d, female − male) in 143 healthy older adults from the Delaware corpus (Cat Rescue, Cinderella, and sandwich tasks) against the main AphasiaBank analysis, for all 68 features; orange = the 19 features with a sex difference in AphasiaBank controls; dashed line = identity. (B) Calibration of norms built from AphasiaBank controls in Delaware controls: absolute difference between the mean z scores of women and men under pooled (orange) and sex-specific (green) age-regression norms, by the feature’s classification in the main analysis; lines connect the same feature, black bars are medians. (C) Reliability, ICC(2,1), in AphasiaBank controls (session to session) and Delaware controls (two sessions 1–4 years apart, *n* = 36), with the nine sex-robust markers by tier.

## Discussion

In 831 AphasiaBank speakers, sex sensitivity of lexical measures was measure-specific and mostly small. About a quarter of the measures differed between women and men, mainly word-class, connective, and readability measures, and about half were demonstrably equivalent. A small female advantage in lexical diversity among PWA was largely explained by aphasia type composition. Few measures were both sensitive to aphasia, robust to sex, and reliable, and the handling of sex, rather than the features themselves, determined whether automated classifiers made sex-dependent errors. The main patterns replicated in an independent corpus.

### Relation to Neurobiological Accounts

The results fit accounts emphasizing female–male similarity in the neural organization of language better than accounts positing qualitative differences. The bilateral-representation account predicts that women should be relatively protected after left-hemisphere damage; the emergent female advantages we observed were small, borderline, and not significant once aphasia type was held constant. This agrees with imaging meta-analyses showing similar lateralization in women and men (Hirnstein et al., 2019; Sommer et al., 2004), with registry data (Hier et al., 1994; Wallentin, 2018), and with lesion modeling in which women’s naming and fluency deficits depended, if anything, more on left-hemisphere pathways (Kernbach et al., 2023). The declarative/procedural account predicts female advantages in retrieval-dependent measures (Ullman et al., 2008), yet lexical diversity and semantic association showed no difference in typical speakers. The differences lay instead in how words were distributed across classes, in connective use, and in readability, the profile reported for large corpora of language use (Argamon et al., 2003; Newman et al., 2008), which a sociolinguistic account explains more simply. Some of the connectives/readability information may also reflect how women and men segment their discourse into utterances, because two readability formulas and the connective rates per utterance depend on utterance length. Overall, the results resemble the brain-level picture of extensive overlap with small, distributed differences (Eliot et al., 2021; Joel et al., 2015): individual measures were mostly equivalent, yet sex could be decoded from them jointly.

The apparent female advantage in diversity among PWA illustrates why sex comparisons in clinical samples require care: pooling across phenotypes places more men in the low tail of the distribution because men were overrepresented in Broca’s aphasia, producing a female advantage even when women and men with the same aphasia type differ little, as the phenotype-specific diversity composites suggest (*d* = 0.06–0.25). Two cautions apply. Aphasia type partly reflects lesion location, which may differ between women and men (Bonkhoff et al., 2021), so adjusting for type may remove part of a genuine sex-related difference; the adjusted estimates retained about three quarters of their size, leaving room for a small residual female advantage, consistent with reports of better recovery in women (Basso et al., 1982; Pizzamiglio et al., 1985) or with differences in severity that we could not measure. And behavioral measures are only indirect evidence about neural organization.

### Equivalence Claims Depend on Reliability

Several measures that looked robust to sex were among the least reliable in controls, particularly the WordNet similarity measures. Low reliability partly reflects low between-speaker variability in typical speakers describing the same pictures, but whatever its source, it shrinks every group difference, so equivalence on an unreliable measure is weak evidence of insensitivity to sex. After a conservative correction, only the Über index and the adjective ratio remained equivalent, and the independent corpus, with known intervals and no treatment, confirmed that these two were among the most reliable measures while the WordNet measures were not. Claims that a measure is unaffected by a speaker characteristic should be accompanied by its reliability.

### Implications for Automated Assessment

Although half of the classifier’s importance came from sex-sensitive features, an unmodified classifier did not produce sex-dependent errors, because the aphasia effects of these features were several times larger than their sex effects. Two common responses to imbalance made things worse: adding sex as an input created a shortcut (Geirhos et al., 2020), and regressing it out removed aphasia information whenever sex and group were confounded. Normalizing features to same-sex reference data, as in clinical normative modeling (Marquand et al., 2016), was the only approach that remained accurate and fair across training compositions. Transformer embeddings encoded sex more strongly than the lexical features but were less prone to the shortcut, presumably because a single input carries little weight among hundreds of informative dimensions. These results parallel findings in medical imaging (Larrazabal et al., 2020). Detecting aphasia in connected speech is an easy problem near ceiling; sex is likely to matter more for harder decisions such as detecting mild or latent aphasia, which should be tested directly.

### Clinical Implications

Table 6 summarizes the practical guidance. Whether a measure is suitable for interpretation against pooled norms depends on three distinct properties, equivalence across sex, test–retest reliability, and sensitivity to aphasia, that need not coincide: a measure can be sex-equivalent yet unreliable, reliable yet insensitive to aphasia, or aphasia-sensitive yet still require sex-referenced norms. The Über index and adjective ratio can be compared with pooled norms. However, adjectives account for only about 4% of words in controls and 3% in people with aphasia. As a result, the adjective ratio can be unreliable in short samples, where one or two adjectives can noticeably change the score. It is therefore best interpreted using longer samples. Lexical density and argumentative connectives per utterance may also be compared with pooled norms. The WordNet similarity and monosemy/hyponymy measures, however, should be considered provisional. For word-class, connective, and readability measures, a pooled norm can misrepresent impairment. For example, on the function-word index, a 65-year-old woman scoring 1.5 *SD* below women of her age would appear only 1.14 *SD* below a pooled norm, whereas a man 1.5 *SD* below men of his age would appear 1.84 *SD* below it, so the same relative deficit could fall on different sides of a −1.5 cutoff. The sex- and age-referenced norms in Supplemental Material S9 address this issue. They halved the gap between women’s and men’s mean z scores in an independent corpus. The calculator converts raw scores into z scores relative to same-sex controls of the same age. This requires using the same measurement pipeline. When lexical diversity is compared across mixed groups of PWA, apparent sex differences should be interpreted only after accounting for aphasia type.

**Table 6.** Practical Guidance for Interpreting Lexical Measures With Respect to Sex.

| Recommendation | Measures | Evidence |
|---|---|---|
| Pooled norms adequate (Tier 1) | Über index; adjective ratio | Moderate-to-large aphasia effect (\|*g*\| ≥ 0.50); sex difference within ±0.30 SD in controls and PWA, also after correction for reliability |
| Pooled norms probably adequate (Tier 2) | Lexical density (LD1); argumentative connectives per utterance | Equivalent in the primary analysis; reliability-corrected difference ≤ 0.40 SD with both the AphasiaBank and the Delaware reliability estimates |
| Provisional; prefer sex-referenced norms (Tier 3) | Wu–Palmer, Leacock–Chodorow, and path similarity; hyponym ratio; monosemous-word ratio | Equivalent in the primary analysis, but poor reliability in AphasiaBank controls (ICC .16–.34) or in the independent sample (Wu–Palmer ICC .05) |
| Use sex-referenced norms | Function-word index; verb, preposition, noun, and noun–verb ratios; connectives; Dale–Chall and Spache readability; Glasgow familiarity and gender association; unresolved measures | Sex difference present in typical speakers (\|*d*\| ≈ 0.2–0.8) or not excluded; norms and calculator in Supplemental Material S9, which reduced women–men calibration gaps from 0.28 to 0.13 SD in an independent corpus |
| Account for aphasia type in mixed PWA groups | Lexical diversity indices (Guiraud’s index, MATTR, HD-D, entropy, Honoré’s R, n-gram TTRs) | No sex difference in controls; small female advantage in pooled PWA that is not significant after adjustment for aphasia type |
| Automated classifiers | Any feature set | Normalize features to same-sex controls; do not add sex as an input or regress it out; report error rates separately for women and men |

*Note.* Based on the pooled comparison of all PWA with controls; phenotype-specific estimates were too imprecise to support recommendations. ICC = session-to-session intraclass correlation, ICC(2,1); MATTR = moving-average type–token ratio; HD-D = hypergeometric distribution index; TTR = type–token ratio. The Über index cleared this screen on its unadjusted effect; its age-, sex-, and site-adjusted aphasia effect is smaller (*d*<sub>adj</sub> = −0.27) than the adjective ratio’s (−0.60) and lexical density’s (−1.24).

For researchers, claims that a measure is insensitive to sex should rest on equivalence tests and reliability, not nonsignificance. Also, claims that aphasia changes a sex difference require an interaction test; and comparisons of PWA with controls should account for differences in sex composition. Developers of automated tools should report error rates separately for women and men and should normalize rather than add or regress out sex.

### Limitations

AphasiaBank records a single binary sex field, which does not separate biological sex from gender identity. Behavioral discourse patterns such as connective use, readability, and utterance length likely reflect a blend of biological, cognitive-linguistic, and sociocultural or pragmatic influences that this design cannot disentangle. Severity, lesion characteristics, time post onset, and education were unavailable for most speakers. AphasiaBank is a multisite convenience sample, and site and group are partly confounded. The phenotype analyses could detect only moderate-to-large differences, and less frequent aphasia types could not be analyzed.

Lexical measures were pooled across discourse tasks, although lexical diversity varies with the text genre (Fergadiotis et al., 2011; Stark, 2019). Reliability was estimated over unknown intervals in AphasiaBank and over long intervals in Delaware, so short-interval test–retest studies are needed before the Tier 2 and Tier 3 markers can be recommended or rejected. The external validation was limited to older adults, three tasks, and 30 men, and depended on automatic task segmentation, so sparse speech on a task or a misplaced task boundary could shift some feature values. The feature inventory was inherited from work on Alzheimer’s disease, and several tools were developed for written text. The classification task was near ceiling, and only English was analyzed. Several measures behave idiosyncratically in aphasic speech: the adaptive MATTR rescales its window to sample length and cancels the aphasia effect that the fixed-window MATTR detects; Dale–Chall rises while Gunning Fog falls because out-of-vocabulary errors count as difficult words even as utterances shorten; and VADER sentiment sits near its ceiling with near-zero reliability. Pooling four discourse genres also means sex differences in relative talkativeness across genres could contribute to word-class differences, a confound the three-task Delaware replication only partly controls.

## Conclusions

The sex sensitivity of lexical measures in aphasic and typical connected speech varies from measure to measure and is mostly small, consistent with substantial behavioral overlap in connected-speech production. Word-class, connective, and readability measures call for sex-informed norms, which we provide and evaluated in an independent corpus of healthy older adults. The Über index and the adjective ratio are the strongest candidates for interpretation against pooled norms, though the adjective ratio has the stronger adjusted aphasia effect. Apparent sex differences in mixed aphasia samples largely reflect aphasia-type composition, and automated tools should handle sex by normalization rather than by adding it as a predictor or regressing it out.

## Acknowledgments

The authors thank the researchers and clinical sites that contributed to AphasiaBank and DementiaBank, and the individuals who provided the language samples analyzed here. AphasiaBank is supported by the National Institute on Deafness and Other Communication Disorders (R01-DC008524), and the DementiaBank Delaware corpus by the National Institute on Aging (RF1AG083823).

Claude (Anthropic) was used to assist with the data analysis and drafting the manuscript. Large language model served as an independent secondary rater in the task-segmentation boundary check reported in the External Validation methods. The authors reviewed, revised, and verified all content, including every reference and all reported results, and take full responsibility for the manuscript.

## Data Availability Statement

AphasiaBank and DementiaBank data are available to TalkBank members under the respective ground rules (https://aphasia.talkbank.org; https://dementia.talkbank.org). Analysis code (feature extraction, statistical analysis, classification, transformer, task segmentation, and external-validation notebooks), all output tables, and the sex-referenced norms calculator are available upon request.

## Supplemental Material

Supplemental Tables S1–S8 (group effects; sex effects; interactions and type-adjusted interactions; session-to-session reliability and reliability-corrected equivalence for all features; classification results; transformer results; external validation; domain composites), the sex-referenced norms calculator (Supplemental Material S9), and Supplemental Figures S1–S5 (heatmap of sex effects; sex decoding; SHAP importance; transformer composition shift; sex probe) are available online.

## Supplemental Material

**Table S1.** Aphasia Effects (All People With Aphasia vs. Controls) for the 68 Features.

| **Feature** | **Domain** | **Control *M* (*SD*)** | **PWA *M* (*SD*)** | **g [95% CI]** | ***d*_adj [95% CI]** | **q** |
|---|---|---|---|---|---|---|
| Lexical density (LD1) | Density | 0.418 (0.0215) | 0.328 (0.0757) | −1.57 [−1.73, −1.42] | −1.24 [−1.45, −1.03] | < .001 |
| Lexical density (LD2) | Density | 0.377 (0.0256) | 0.344 (0.0905) | −0.48 [−0.62, −0.34] | −0.50 [−0.71, −0.28] | < .001 |
| Function-word index | Density | 0.544 (0.0243) | 0.457 (0.13) | −0.89 [−1.04, −0.75] | −0.73 [−0.98, −0.47] | < .001 |
| Adjective ratio | Density | 0.041 (0.00854) | 0.0309 (0.0181) | −0.70 [−0.84, −0.55] | −0.60 [−0.80, −0.39] | < .001 |
| Noun ratio | Density | 0.16 (0.0214) | 0.132 (0.0437) | −0.79 [−0.93, −0.64] | −0.66 [−0.88, −0.43] | < .001 |
| Verb ratio | Density | 0.147 (0.014) | 0.111 (0.0405) | −1.13 [−1.28, −0.98] | −0.80 [−1.01, −0.59] | < .001 |
| Preposition ratio | Density | 0.0879 (0.0112) | 0.0458 (0.0262) | −2.03 [−2.20, −1.87] | −1.86 [−2.09, −1.62] | < .001 |
| Adverb ratio | Density | 0.0707 (0.0142) | 0.0534 (0.032) | −0.68 [−0.82, −0.54] | −0.58 [−0.80, −0.36] | < .001 |
| Noun–verb ratio | Density | 1.1 (0.183) | 1.48 (1.31) | 0.39 [0.26, 0.53] | 0.21 [0.02, 0.39] | .037 |
| Adjective–noun ratio | Density | 0.262 (0.067) | 0.251 (0.165) | −0.08 [−0.22, 0.06] | −0.02 [−0.25, 0.21] | .893 |
| Number of different words | Diversity | 550 (242) | 269 (172) | −1.35 [−1.51, −1.20] | −1.26 [−1.48, −1.05] | < .001 |
| Type–token ratio | Diversity | 0.278 (0.0702) | 0.269 (0.097) | −0.11 [−0.25, 0.03] | −0.33 [−0.52, −0.14] | .001 |
| Guiraud’s index | Diversity | 11.7 (1.63) | 7.65 (2.32) | −1.99 [−2.15, −1.82] | −1.75 [−1.98, −1.52] | < .001 |
| MATTR (10-word) | Diversity | 0.922 (0.0141) | 0.819 (0.0892) | −1.55 [−1.71, −1.39] | −1.30 [−1.55, −1.06] | < .001 |
| MATTR (adaptive) | Diversity | 0.529 (0.0983) | 0.526 (0.12) | −0.02 [−0.16, 0.11] | −0.23 [−0.42, −0.03] | .029 |
| MTLD | Diversity | 44.2 (7.9) | 20.9 (9.6) | −2.63 [−2.82, −2.45] | −2.36 [−2.60, −2.12] | < .001 |
| HD-D | Diversity | 0.812 (0.0202) | 0.706 (0.111) | −1.28 [−1.43, −1.13] | −1.10 [−1.33, −0.87] | < .001 |
| Herdan’s C | Diversity | 0.827 (0.019) | 0.794 (0.0453) | −0.92 [−1.07, −0.78] | −0.93 [−1.15, −0.70] | < .001 |
| Brunet’s W | Diversity | 14.7 (0.899) | 15.7 (2.21) | 0.57 [0.44, 0.71] | 0.81 [0.62, 1.01] | < .001 |
| Über index | Diversity | 9.11 (1.02) | 8.45 (1.36) | −0.54 [−0.68, −0.40] | −0.27 [−0.47, −0.07] | .011 |
| Yule’s K | Diversity | 144 (26.4) | 355 (499) | 0.58 [0.44, 0.72] | 0.55 [0.25, 0.86] | < .001 |
| Sichel’s S | Diversity | 0.171 (0.0191) | 0.169 (0.0394) | −0.06 [−0.20, 0.07] | 0.00 [−0.21, 0.21] | .999 |
| Maas index | Diversity | 0.231 (0.067) | 0.293 (0.121) | 0.62 [0.48, 0.76] | 0.72 [0.50, 0.95] | < .001 |
| Honoré’s R | Diversity | 726 (55.7) | 625 (99.1) | −1.23 [−1.38, −1.08] | −0.97 [−1.16, −0.78] | < .001 |
| Honoré’s R (variant) | Diversity | 0.553 (0.0431) | 0.528 (0.0832) | −0.36 [−0.50, −0.23] | −0.48 [−0.70, −0.27] | < .001 |
| Entropy | Diversity | 7.53 (0.383) | 6.35 (1.08) | −1.42 [−1.58, −1.27] | −1.14 [−1.36, −0.92] | < .001 |
| Bigram TTR | Diversity | 0.765 (0.0608) | 0.713 (0.103) | −0.60 [−0.74, −0.46] | −0.69 [−0.90, −0.48] | < .001 |
| Bigram Guiraud | Diversity | 34 (9.26) | 22.3 (9.28) | −1.25 [−1.40, −1.10] | −1.07 [−1.29, −0.85] | < .001 |
| Trigram TTR | Diversity | 0.947 (0.0213) | 0.912 (0.071) | −0.64 [−0.78, −0.50] | −0.62 [−0.87, −0.37] | < .001 |
| Trigram Guiraud | Diversity | 42.8 (13.9) | 29.2 (13.3) | −1.00 [−1.15, −0.86] | −0.83 [−1.05, −0.61] | < .001 |
| Four-gram TTR | Diversity | 0.986 (0.00928) | 0.969 (0.0495) | −0.44 [−0.58, −0.31] | −0.36 [−0.63, −0.08] | .015 |
| Four-gram Guiraud | Diversity | 44.7 (15.1) | 31.1 (14.4) | −0.92 [−1.07, −0.78] | −0.75 [−0.96, −0.53] | < .001 |
| Wu–Palmer similarity | Semantic association | 0.247 (0.0102) | 0.306 (0.0815) | 0.98 [0.83, 1.12] | 0.66 [0.53, 0.78] | < .001 |
| Path similarity | Semantic association | 0.107 (0.00849) | 0.166 (0.0913) | 0.88 [0.74, 1.02] | 0.59 [0.47, 0.72] | < .001 |
| Leacock–Chodorow similarity | Semantic association | 1.13 (0.0399) | 1.34 (0.267) | 1.10 [0.95, 1.25] | 0.79 [0.64, 0.94] | < .001 |
| GloVe-50 similarity | Semantic association | 0.365 (0.0317) | 0.35 (0.0697) | −0.27 [−0.41, −0.14] | 0.02 [−0.18, 0.23] | .854 |
| GloVe-100 similarity | Semantic association | 0.309 (0.0298) | 0.299 (0.0663) | −0.18 [−0.32, −0.04] | 0.08 [−0.13, 0.29] | .515 |
| GloVe-200 similarity | Semantic association | 0.247 (0.0266) | 0.242 (0.0589) | −0.10 [−0.24, 0.03] | 0.14 [−0.06, 0.35] | .210 |
| GloVe-300 similarity | Semantic association | 0.183 (0.0234) | 0.181 (0.0509) | −0.03 [−0.16, 0.11] | 0.20 [−0.01, 0.41] | .078 |
| word2vec similarity | Semantic association | 0.114 (0.0113) | 0.127 (0.0257) | 0.64 [0.50, 0.78] | 0.55 [0.32, 0.77] | < .001 |
| Pointwise mutual information | Semantic association | 2.05 (0.124) | 1.86 (1.07) | −0.24 [−0.38, −0.10] | 0.01 [−0.31, 0.32] | .989 |
| Rare content words | Sophistication | 0.186 (0.0305) | 0.194 (0.107) | 0.11 [−0.03, 0.24] | 0.03 [−0.18, 0.23] | .854 |
| Mean word frequency | Sophistication | 5.26 (0.094) | 5.27 (0.286) | 0.05 [−0.08, 0.19] | 0.16 [−0.07, 0.38] | .210 |
| Hapax legomena ratio | Sophistication | 0.156 (0.0507) | 0.148 (0.0808) | −0.12 [−0.26, 0.01] | −0.33 [−0.52, −0.14] | .001 |
| General-purpose verbs | Sophistication | 0.324 (0.0526) | 0.284 (0.147) | −0.35 [−0.49, −0.21] | −0.17 [−0.40, 0.06] | .185 |
| Irregular-verb ratio | Sophistication | 0.252 (0.0862) | 0.217 (0.135) | −0.31 [−0.45, −0.17] | −0.27 [−0.47, −0.08] | .010 |
| Monosemous-word ratio | Specificity | 0.0697 (0.0161) | 0.0513 (0.0367) | −0.64 [−0.78, −0.50] | −0.49 [−0.67, −0.30] | < .001 |
| Senses per word | Specificity | 12 (0.819) | 11.2 (2.23) | −0.49 [−0.62, −0.35] | −0.36 [−0.57, −0.15] | .001 |
| Hyponym ratio | Specificity | 13.4 (1.58) | 11.7 (3.71) | −0.58 [−0.72, −0.44] | −0.54 [−0.72, −0.36] | < .001 |
| Familiarity (Glasgow) | Psycholinguistic | 6.11 (0.0745) | 6.15 (0.169) | 0.32 [0.18, 0.46] | 0.38 [0.15, 0.62] | .002 |
| Concreteness (Glasgow) | Psycholinguistic | 5.66 (0.239) | 5.67 (0.431) | 0.02 [−0.12, 0.16] | 0.07 [−0.15, 0.29] | .577 |
| Imageability (Glasgow) | Psycholinguistic | 5.79 (0.241) | 5.81 (0.409) | 0.04 [−0.10, 0.18] | 0.09 [−0.14, 0.32] | .500 |
| Age of acquisition (Glasgow) | Psycholinguistic | 2.58 (0.169) | 2.5 (0.236) | −0.40 [−0.54, −0.26] | −0.37 [−0.62, −0.12] | .005 |
| Arousal (Glasgow) | Psycholinguistic | 4.75 (0.0835) | 4.79 (0.254) | 0.21 [0.08, 0.35] | 0.29 [0.12, 0.46] | .001 |
| Valence (Glasgow) | Psycholinguistic | 5.74 (0.117) | 5.81 (0.348) | 0.26 [0.12, 0.40] | 0.30 [0.11, 0.49] | .004 |
| Dominance (Glasgow) | Psycholinguistic | 5.36 (0.0832) | 5.47 (0.285) | 0.50 [0.36, 0.64] | 0.27 [0.06, 0.47] | .016 |
| Semantic size (Glasgow) | Psycholinguistic | 4.16 (0.12) | 4.16 (0.249) | 0.02 [−0.11, 0.16] | 0.12 [−0.05, 0.30] | .196 |
| Gender association (Glasgow) | Psycholinguistic | 3.86 (0.0785) | 3.91 (0.211) | 0.28 [0.14, 0.42] | 0.11 [−0.08, 0.31] | .295 |
| Connectives per word | Connectives, sentiment, readability | 0.0897 (0.0221) | 0.0763 (0.0403) | −0.40 [−0.54, −0.27] | −0.24 [−0.45, −0.02] | .041 |
| Connectives per utterance | Connectives, sentiment, readability | 0.883 (0.252) | 0.508 (0.313) | −1.30 [−1.45, −1.15] | −1.08 [−1.29, −0.86] | < .001 |
| Argumentative connectives per word | Connectives, sentiment, readability | 0.00718 (0.00312) | 0.00711 (0.00748) | −0.01 [−0.15, 0.12] | 0.20 [−0.10, 0.50] | .226 |
| Argumentative connectives/utterance | Connectives, sentiment, readability | 0.0706 (0.0324) | 0.0459 (0.0432) | −0.64 [−0.78, −0.50] | −0.39 [−0.64, −0.13] | .005 |
| Sentiment (TextBlob) | Connectives, sentiment, readability | 0.115 (0.0572) | 0.179 (0.146) | 0.56 [0.42, 0.70] | 0.38 [0.15, 0.61] | .002 |
| Sentiment (VADER) | Connectives, sentiment, readability | 0.919 (0.339) | 0.93 (0.27) | 0.04 [−0.10, 0.17] | −0.05 [−0.28, 0.18] | .754 |
| Sentiment (SentiWordNet) | Connectives, sentiment, readability | 0.0316 (0.0169) | 0.0486 (0.0417) | 0.52 [0.38, 0.66] | 0.47 [0.26, 0.68] | < .001 |
| Gunning Fog | Connectives, sentiment, readability | 6.2 (0.879) | 3.66 (1.51) | −2.03 [−2.19, −1.86] | −1.75 [−1.98, −1.53] | < .001 |
| Spache | Connectives, sentiment, readability | 3.21 (0.306) | 2.8 (0.427) | −1.09 [−1.24, −0.94] | −1.13 [−1.35, −0.91] | < .001 |
| Dale–Chall | Connectives, sentiment, readability | 7.06 (0.527) | 9.11 (2.34) | 1.17 [1.02, 1.32] | 0.91 [0.66, 1.16] | < .001 |

*Note.* *g* = unadjusted Hedges’ g; *d*<sub>adj</sub> = age-, sex-, and site-adjusted difference (PWA − controls) divided by the pooled within-group SD; *q* = FDR-corrected across 68 features.

**Table S2.**
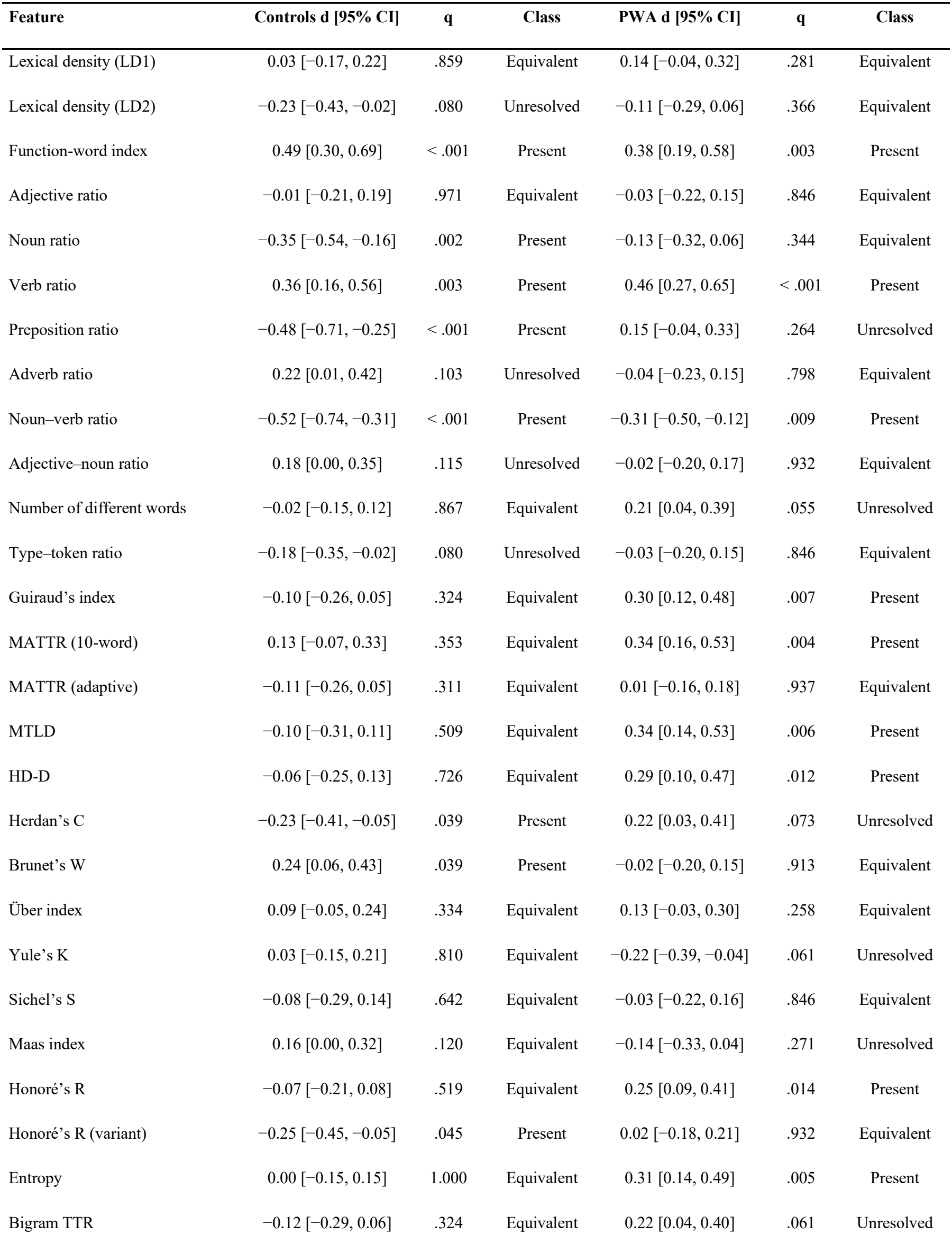
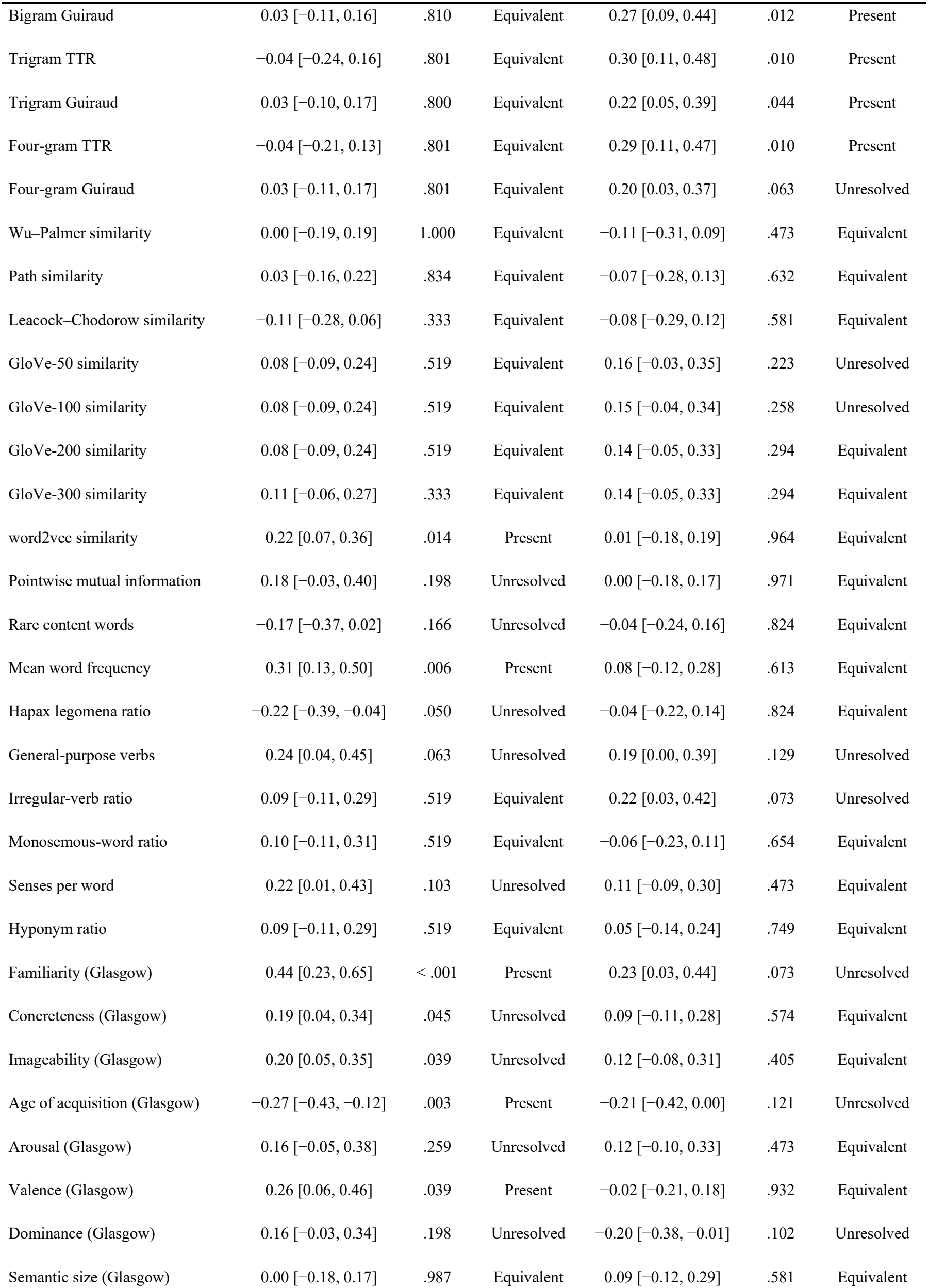
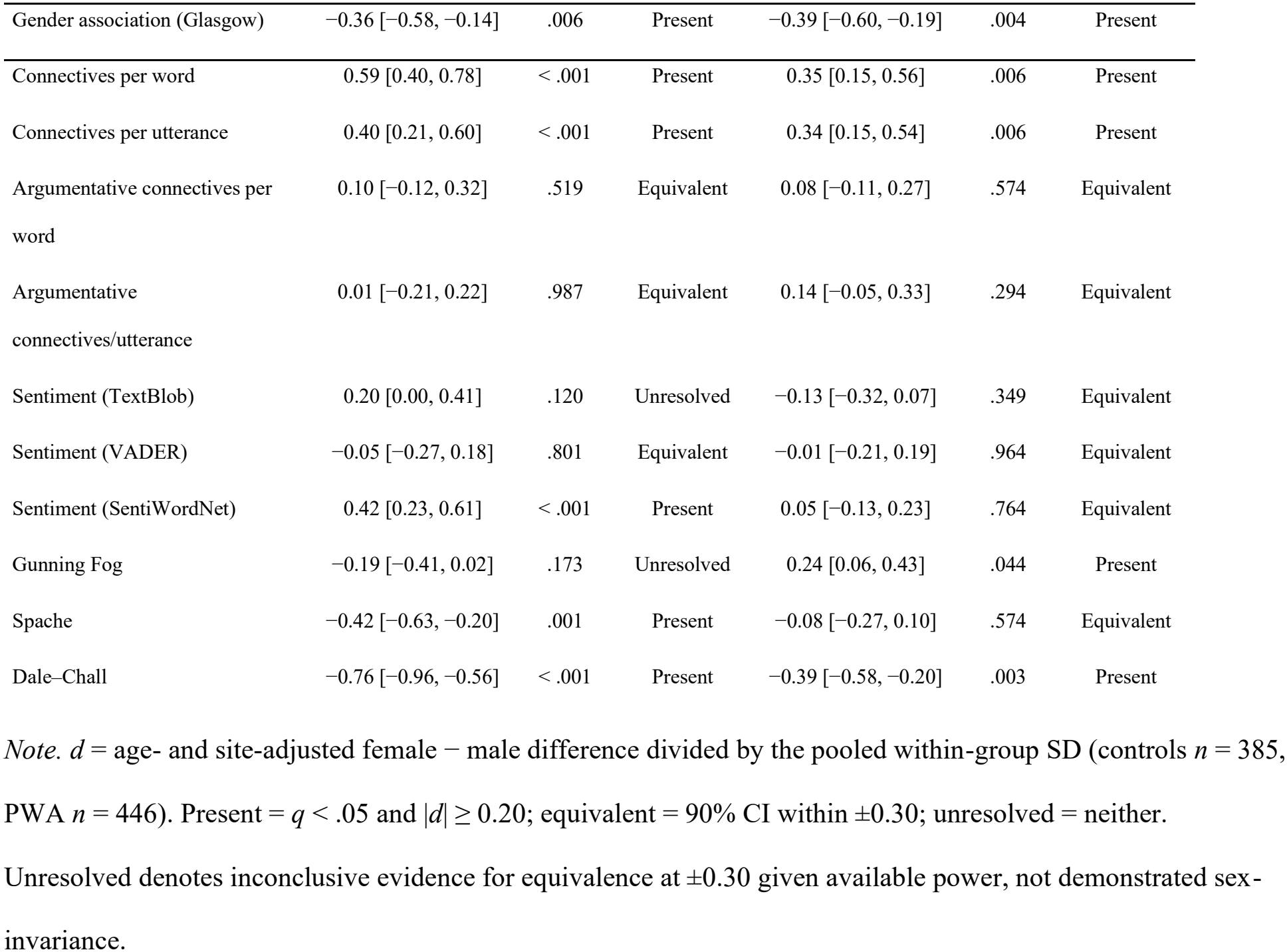
Sex Effects (Female − Male) for the 68 Features in Controls and People With Aphasia.

**Table S3.** Sex × Aphasia Interactions (All PWA vs. Controls) Before and After Adjustment for Aphasia Type.

| **Feature** | **Interaction d [95% CI]** | **q** | **Type-adjusted d [95% CI]** | **q** | **Retained (%)** |
|---|---|---|---|---|---|
| Lexical density (LD1) | 0.16 [−0.09, 0.42] | .503 | 0.08 [−0.16, 0.31] | .779 | — |
| Lexical density (LD2) | −0.05 [−0.30, 0.19] | .860 | −0.06 [−0.31, 0.19] | .883 | — |
| Function-word index | 0.35 [0.09, 0.62] | .044 | 0.24 [0.00, 0.48] | .194 | 68 |
| Adjective ratio | −0.05 [−0.30, 0.21] | .882 | −0.05 [−0.30, 0.21] | .909 | — |
| Noun ratio | 0.07 [−0.20, 0.33] | .820 | 0.04 [−0.22, 0.30] | .918 | — |
| Verb ratio | 0.43 [0.17, 0.70] | .026 | 0.32 [0.08, 0.57] | .093 | 75 |
| Preposition ratio | 0.42 [0.15, 0.69] | .026 | 0.28 [0.04, 0.51] | .118 | 67 |
| Adverb ratio | −0.22 [−0.49, 0.05] | .336 | −0.24 [−0.50, 0.01] | .222 | — |
| Noun–verb ratio | −0.34 [−0.61, −0.07] | .063 | −0.25 [−0.51, 0.00] | .194 | — |
| Adjective–noun ratio | −0.13 [−0.38, 0.11] | .541 | −0.11 [−0.36, 0.13] | .738 | — |
| Number of different words | 0.15 [−0.08, 0.38] | .503 | 0.11 [−0.11, 0.33] | .707 | — |
| Type–token ratio | 0.14 [−0.11, 0.38] | .541 | 0.15 [−0.10, 0.39] | .630 | — |
| Guiraud’s index | 0.39 [0.15, 0.64] | .026 | 0.31 [0.09, 0.52] | .093 | 78 |
| MATTR (10-word) | 0.41 [0.16, 0.66] | .026 | 0.32 [0.09, 0.56] | .093 | 79 |
| MATTR (adaptive) | 0.12 [−0.11, 0.35] | .541 | 0.15 [−0.08, 0.38] | .580 | — |
| MTLD | 0.40 [0.11, 0.69] | .035 | 0.35 [0.08, 0.62] | .090 | 87 |
| HD-D | 0.37 [0.13, 0.62] | .026 | 0.28 [0.05, 0.50] | .110 | 74 |
| Herdan’s C | 0.40 [0.14, 0.66] | .026 | 0.34 [0.09, 0.60] | .093 | 85 |
| Brunet’s W | −0.16 [−0.40, 0.09] | .503 | −0.17 [−0.41, 0.08] | .549 | — |
| Über index | 0.04 [−0.18, 0.27] | .882 | −0.01 [−0.23, 0.21] | .945 | — |
| Yule’s K | −0.27 [−0.51, −0.04] | .086 | −0.23 [−0.47, 0.01] | .221 | — |
| Sichel’s S | 0.02 [−0.25, 0.29] | .930 | 0.02 [−0.25, 0.29] | .944 | — |
| Maas index | −0.29 [−0.55, −0.04] | .086 | −0.27 [−0.53, −0.02] | .164 | — |
| Honoré’s R | 0.32 [0.10, 0.55] | .033 | 0.23 [0.03, 0.44] | .141 | 73 |
| Honoré’s R (variant) | 0.19 [−0.09, 0.47] | .503 | 0.18 [−0.10, 0.46] | .580 | — |
| Entropy | 0.38 [0.14, 0.61] | .026 | 0.28 [0.07, 0.48] | .093 | 74 |
| Bigram TTR | 0.34 [0.09, 0.59] | .041 | 0.32 [0.07, 0.58] | .107 | 95 |
| Bigram Guiraud | 0.19 [−0.04, 0.42] | .321 | 0.13 [−0.08, 0.35] | .589 | — |
| Trigram TTR | 0.37 [0.12, 0.63] | .026 | 0.35 [0.10, 0.61] | .093 | 94 |
| Trigram Guiraud | 0.14 [−0.09, 0.36] | .528 | 0.08 [−0.13, 0.30] | .756 | — |
| Four-gram TTR | 0.36 [0.12, 0.61] | .026 | 0.35 [0.10, 0.60] | .093 | 96 |
| Four-gram Guiraud | 0.12 [−0.10, 0.35] | .541 | 0.07 [−0.15, 0.28] | .779 | — |
| Wu–Palmer similarity | −0.14 [−0.42, 0.13] | .541 | −0.06 [−0.33, 0.21] | .883 | — |
| Path similarity | −0.10 [−0.38, 0.17] | .666 | −0.02 [−0.29, 0.25] | .944 | — |
| Leacock–Chodorow similarity | −0.10 [−0.37, 0.18] | .694 | −0.02 [−0.29, 0.25] | .944 | — |
| GloVe-50 similarity | 0.16 [−0.10, 0.42] | .528 | 0.11 [−0.13, 0.36] | .738 | — |
| GloVe-100 similarity | 0.15 [−0.11, 0.40] | .541 | 0.10 [−0.15, 0.34] | .756 | — |
| GloVe-200 similarity | 0.12 [−0.13, 0.38] | .567 | 0.08 [−0.17, 0.33] | .779 | — |
| GloVe-300 similarity | 0.11 [−0.15, 0.36] | .629 | 0.06 [−0.18, 0.31] | .860 | — |
| word2vec similarity | −0.11 [−0.35, 0.13] | .610 | −0.09 [−0.32, 0.14] | .756 | — |
| Pointwise mutual information | −0.01 [−0.24, 0.23] | .975 | 0.04 [−0.19, 0.27] | .918 | — |
| Rare content words | 0.00 [−0.27, 0.27] | .975 | 0.08 [−0.18, 0.34] | .779 | — |
| Mean word frequency | −0.05 [−0.32, 0.23] | .882 | −0.11 [−0.37, 0.15] | .751 | — |
| Hapax legomena ratio | 0.13 [−0.13, 0.39] | .559 | 0.14 [−0.11, 0.39] | .681 | — |
| General-purpose verbs | 0.11 [−0.16, 0.38] | .629 | 0.02 [−0.24, 0.28] | .944 | — |
| Irregular-verb ratio | 0.19 [−0.08, 0.47] | .464 | 0.11 [−0.15, 0.38] | .751 | — |
| Monosemous-word ratio | −0.12 [−0.36, 0.12] | .559 | −0.12 [−0.36, 0.12] | .702 | — |
| Senses per word | 0.03 [−0.24, 0.30] | .909 | −0.03 [−0.29, 0.23] | .944 | — |
| Hyponym ratio | 0.01 [−0.26, 0.27] | .975 | −0.06 [−0.31, 0.20] | .883 | — |
| Familiarity (Glasgow) | 0.10 [−0.19, 0.39] | .694 | 0.05 [−0.23, 0.34] | .909 | — |
| Concreteness (Glasgow) | 0.01 [−0.26, 0.28] | .975 | −0.02 [−0.28, 0.24] | .944 | — |
| Imageability (Glasgow) | 0.04 [−0.22, 0.31] | .887 | 0.01 [−0.25, 0.27] | .965 | — |
| Age of acquisition (Glasgow) | −0.04 [−0.31, 0.23] | .902 | −0.01 [−0.29, 0.26] | .945 | — |
| Arousal (Glasgow) | 0.09 [−0.20, 0.38] | .747 | 0.13 [−0.18, 0.43] | .756 | — |
| Valence (Glasgow) | −0.15 [−0.42, 0.11] | .541 | −0.16 [−0.43, 0.11] | .630 | — |
| Dominance (Glasgow) | −0.34 [−0.59, −0.09] | .041 | −0.32 [−0.56, −0.07] | .100 | 93 |
| Semantic size (Glasgow) | 0.10 [−0.17, 0.37] | .666 | 0.11 [−0.17, 0.39] | .756 | — |
| Gender association (Glasgow) | −0.33 [−0.62, −0.04] | .090 | −0.32 [−0.62, −0.03] | .161 | — |
| Connectives per word | 0.03 [−0.24, 0.31] | .909 | 0.00 [−0.28, 0.28] | .999 | — |
| Connectives per utterance | −0.01 [−0.29, 0.27] | .975 | −0.08 [−0.34, 0.17] | .779 | — |
| Argumentative connectives per word | 0.05 [−0.22, 0.32] | .882 | 0.05 [−0.21, 0.32] | .900 | — |
| Argumentative connectives/utterance | 0.12 [−0.16, 0.40] | .629 | 0.09 [−0.18, 0.37] | .779 | — |
| Sentiment (TextBlob) | −0.26 [−0.53, 0.00] | .181 | −0.25 [−0.52, 0.02] | .222 | — |
| Sentiment (VADER) | 0.04 [−0.26, 0.34] | .902 | 0.03 [−0.28, 0.34] | .944 | — |
| Sentiment (SentiWordNet) | −0.15 [−0.40, 0.10] | .528 | −0.13 [−0.37, 0.12] | .694 | — |
| Gunning Fog | 0.39 [0.13, 0.66] | .026 | 0.28 [0.04, 0.52] | .118 | 72 |
| Spache | 0.20 [−0.08, 0.48] | .455 | 0.15 [−0.13, 0.42] | .694 | — |
| Dale–Chall | −0.28 [−0.55, −0.02] | .131 | −0.17 [−0.41, 0.07] | .534 | — |

*Note.* Interaction = change in the female − male difference from controls to PWA, standardized by the SD pooled over the four sex × group cells, adjusted for age and site. Type-adjusted = same model with WAB subtype indicators for PWA (reference = anomic). Retained = adjusted / primary estimate.

**Table S4.**
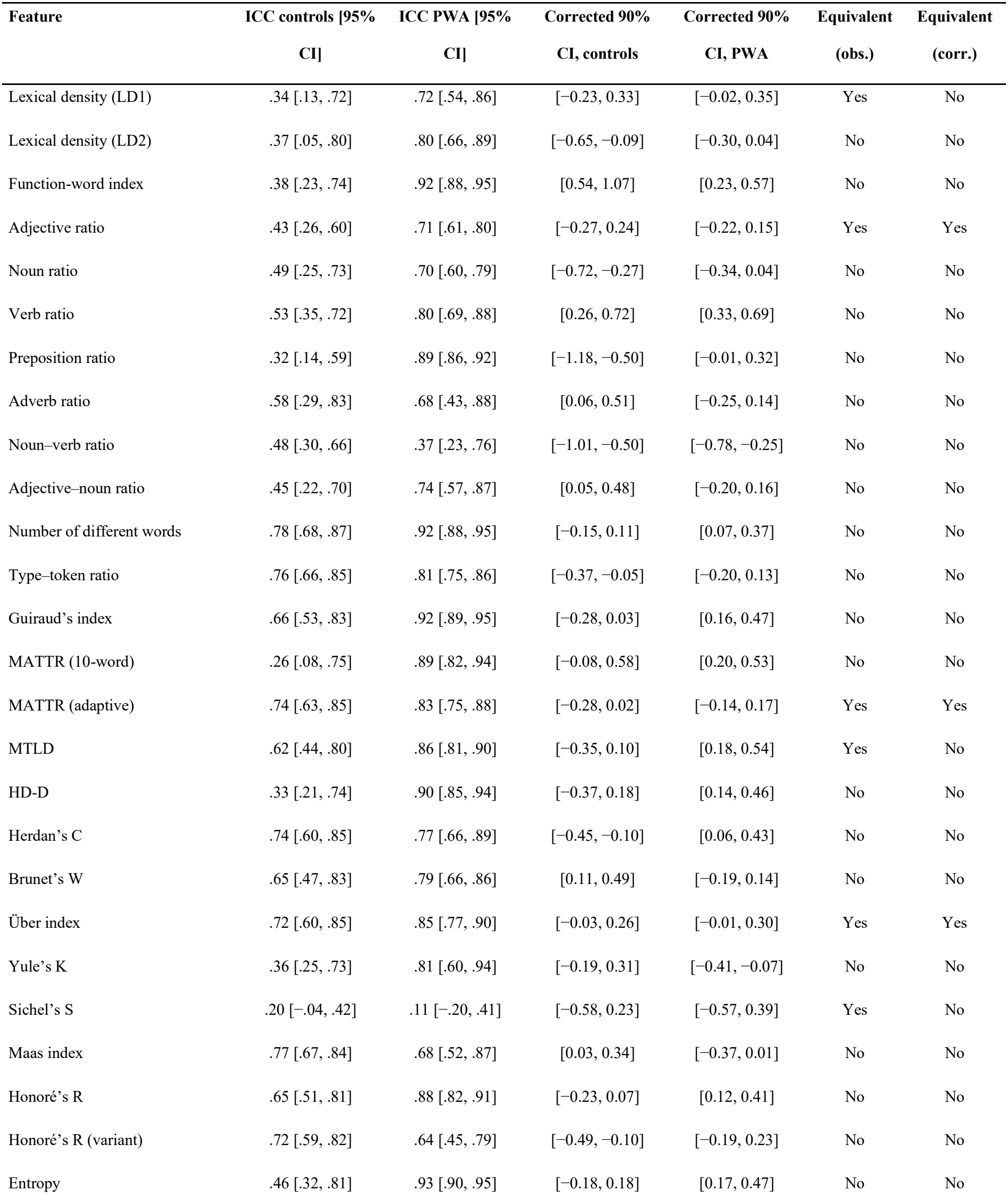
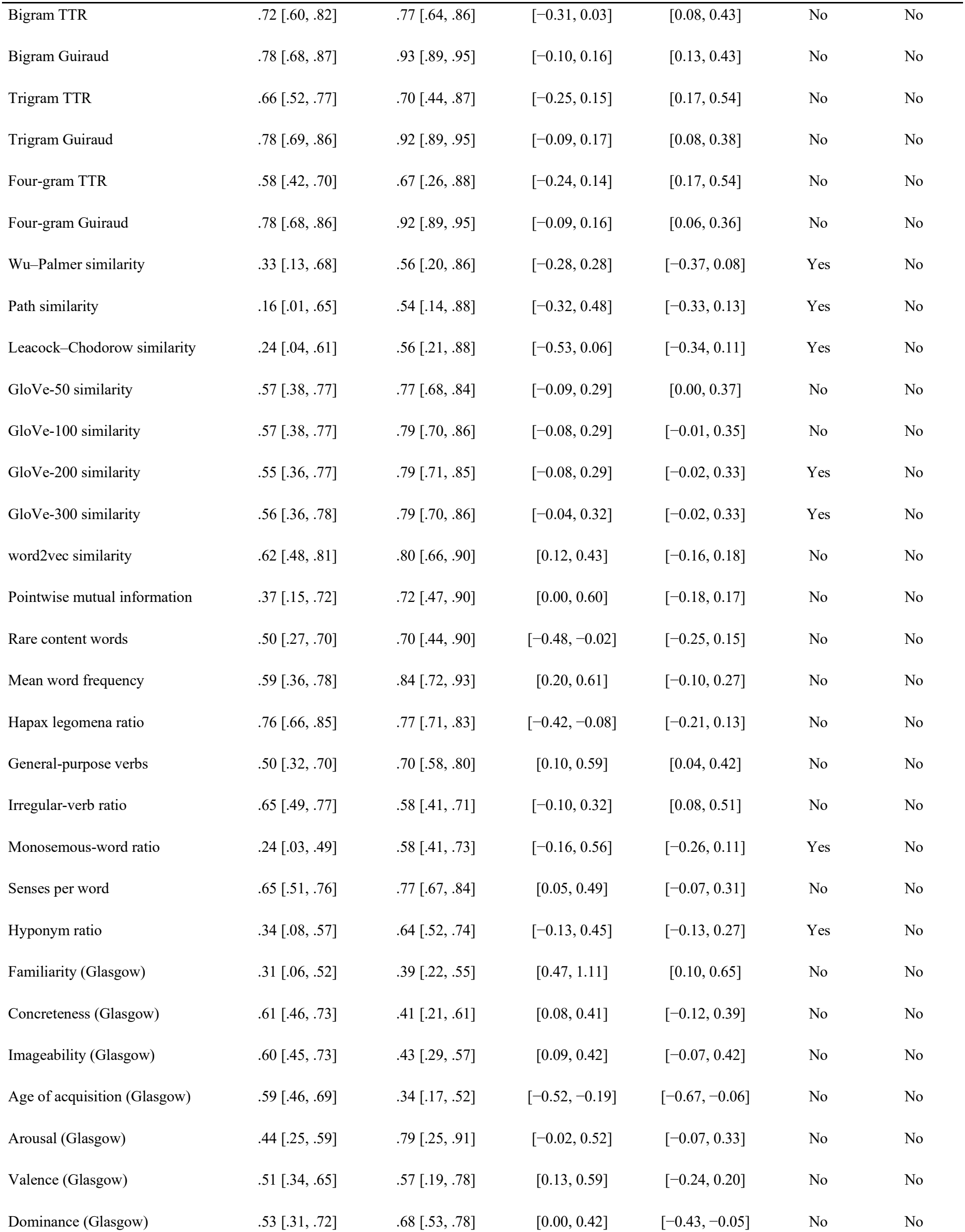
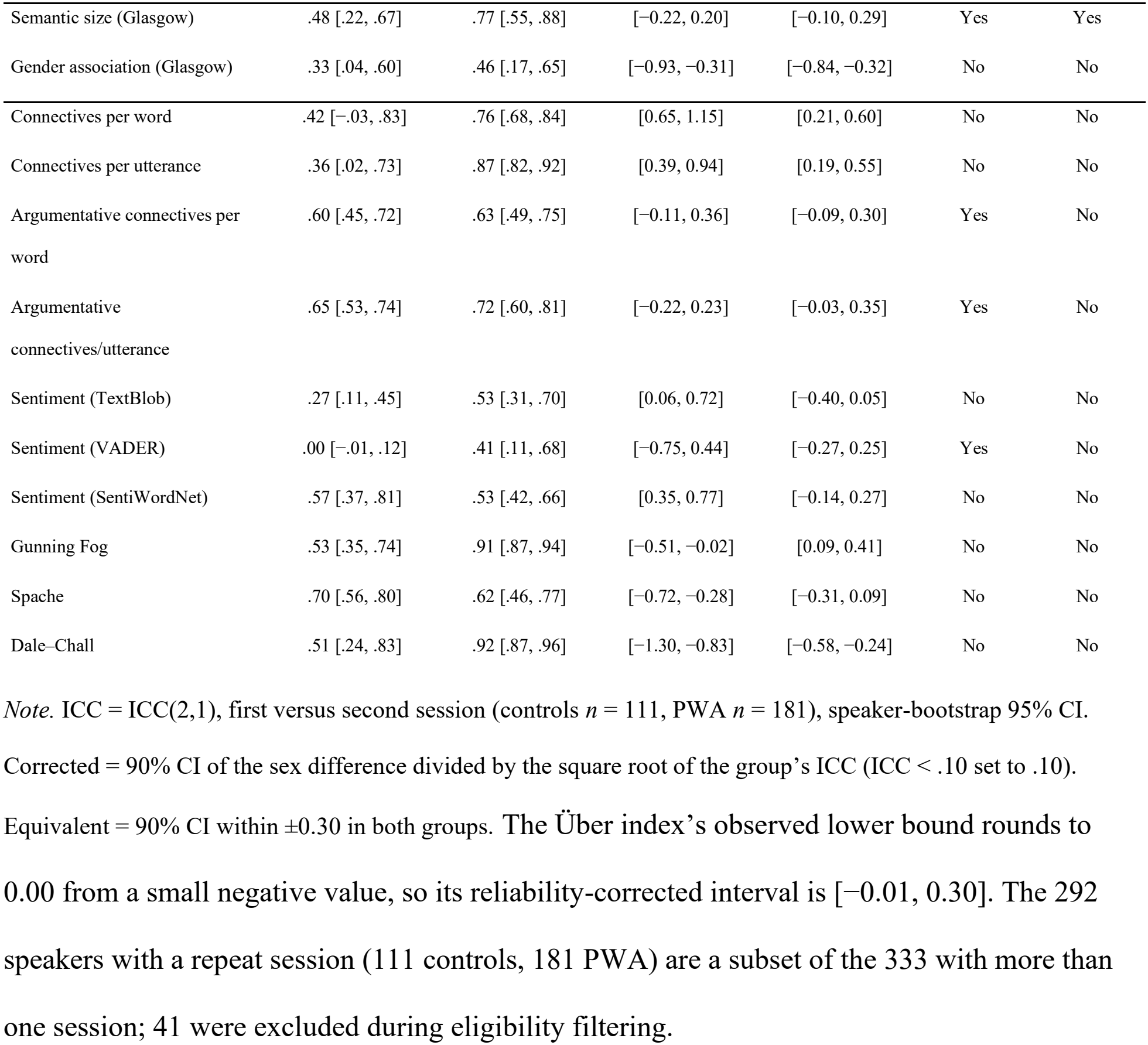
Session-to-Session Reliability and Reliability-Corrected Sex Equivalence for the 68 Features.

| **Feature** | **ICC controls [95% CI]** | **ICC PWA [95% CI]** | **Corrected 90% CI, controls** | **Corrected 90% CI, PWA** | **Equivalent (obs.)** | **Equivalent (corr.)** |
|---|---|---|---|---|---|---|
| Lexical density (LD1) | .34 [.13, .72] | .72 [.54, .86] | [−0.23, 0.33] | [−0.02, 0.35] | Yes | No |
| Lexical density (LD2) | .37 [.05, .80] | .80 [.66, .89] | [−0.65, −0.09] | [−0.30, 0.04] | No | No |
| Function-word index | .38 [.23, .74] | .92 [.88, .95] | [0.54, 1.07] | [0.23, 0.57] | No | No |
| Adjective ratio | .43 [.26, .60] | .71 [.61, .80] | [−0.27, 0.24] | [−0.22, 0.15] | Yes | Yes |
| Noun ratio | .49 [.25, .73] | .70 [.60, .79] | [−0.72, −0.27] | [−0.34, 0.04] | No | No |
| Verb ratio | .53 [.35, .72] | .80 [.69, .88] | [0.26, 0.72] | [0.33, 0.69] | No | No |
| Preposition ratio | .32 [.14, .59] | .89 [.86, .92] | [−1.18, −0.50] | [−0.01, 0.32] | No | No |
| Adverb ratio | .58 [.29, .83] | .68 [.43, .88] | [0.06, 0.51] | [−0.25, 0.14] | No | No |
| Noun–verb ratio | .48 [.30, .66] | .37 [.23, .76] | [−1.01, −0.50] | [−0.78, −0.25] | No | No |
| Adjective–noun ratio | .45 [.22, .70] | .74 [.57, .87] | [0.05, 0.48] | [−0.20, 0.16] | No | No |
| Number of different words | .78 [.68, .87] | .92 [.88, .95] | [−0.15, 0.11] | [0.07, 0.37] | No | No |
| Type–token ratio | .76 [.66, .85] | .81 [.75, .86] | [−0.37, −0.05] | [−0.20, 0.13] | No | No |
| Guiraud’s index | .66 [.53, .83] | .92 [.89, .95] | [−0.28, 0.03] | [0.16, 0.47] | No | No |
| MATTR (10-word) | .26 [.08, .75] | .89 [.82, .94] | [−0.08, 0.58] | [0.20, 0.53] | No | No |
| MATTR (adaptive) | .74 [.63, .85] | .83 [.75, .88] | [−0.28, 0.02] | [−0.14, 0.17] | Yes | Yes |
| MTLD | .62 [.44, .80] | .86 [.81, .90] | [−0.35, 0.10] | [0.18, 0.54] | Yes | No |
| HD-D | .33 [.21, .74] | .90 [.85, .94] | [−0.37, 0.18] | [0.14, 0.46] | No | No |
| Herdan’s C | .74 [.60, .85] | .77 [.66, .89] | [−0.45, −0.10] | [0.06, 0.43] | No | No |
| Brunet’s W | .65 [.47, .83] | .79 [.66, .86] | [0.11, 0.49] | [−0.19, 0.14] | No | No |
| Über index | .72 [.60, .85] | .85 [.77, .90] | [−0.03, 0.26] | [−0.01, 0.30] | Yes | Yes |
| Yule’s K | .36 [.25, .73] | .81 [.60, .94] | [−0.19, 0.31] | [−0.41, −0.07] | No | No |
| Sichel’s S | .20 [−.04, .42] | .11 [−.20, .41] | [−0.58, 0.23] | [−0.57, 0.39] | Yes | No |
| Maas index | .77 [.67, .84] | .68 [.52, .87] | [0.03, 0.34] | [−0.37, 0.01] | No | No |
| Honoré’s R | .65 [.51, .81] | .88 [.82, .91] | [−0.23, 0.07] | [0.12, 0.41] | No | No |
| Honoré’s R (variant) | .72 [.59, .82] | .64 [.45, .79] | [−0.49, −0.10] | [−0.19, 0.23] | No | No |
| Entropy | .46 [.32, .81] | .93 [.90, .95] | [−0.18, 0.18] | [0.17, 0.47] | No | No |
| Bigram TTR | .72 [.60, .82] | .77 [.64, .86] | [−0.31, 0.03] | [0.08, 0.43] | No | No |
| Bigram Guiraud | .78 [.68, .87] | .93 [.89, .95] | [−0.10, 0.16] | [0.13, 0.43] | No | No |
| Trigram TTR | .66 [.52, .77] | .70 [.44, .87] | [−0.25, 0.15] | [0.17, 0.54] | No | No |
| Trigram Guiraud | .78 [.69, .86] | .92 [.89, .95] | [−0.09, 0.17] | [0.08, 0.38] | No | No |
| Four-gram TTR | .58 [.42, .70] | .67 [.26, .88] | [−0.24, 0.14] | [0.17, 0.54] | No | No |
| Four-gram Guiraud | .78 [.68, .86] | .92 [.89, .95] | [−0.09, 0.16] | [0.06, 0.36] | No | No |
| Wu–Palmer similarity | .33 [.13, .68] | .56 [.20, .86] | [−0.28, 0.28] | [−0.37, 0.08] | Yes | No |
| Path similarity | .16 [.01, .65] | .54 [.14, .88] | [−0.32, 0.48] | [−0.33, 0.13] | Yes | No |
| Leacock–Chodorow similarity | .24 [.04, .61] | .56 [.21, .88] | [−0.53, 0.06] | [−0.34, 0.11] | Yes | No |
| GloVe-50 similarity | .57 [.38, .77] | .77 [.68, .84] | [−0.09, 0.29] | [0.00, 0.37] | No | No |
| GloVe-100 similarity | .57 [.38, .77] | .79 [.70, .86] | [−0.08, 0.29] | [−0.01, 0.35] | No | No |
| GloVe-200 similarity | .55 [.36, .77] | .79 [.71, .85] | [−0.08, 0.29] | [−0.02, 0.33] | Yes | No |
| GloVe-300 similarity | .56 [.36, .78] | .79 [.70, .86] | [−0.04, 0.32] | [−0.02, 0.33] | Yes | No |
| word2vec similarity | .62 [.48, .81] | .80 [.66, .90] | [0.12, 0.43] | [−0.16, 0.18] | No | No |
| Pointwise mutual information | .37 [.15, .72] | .72 [.47, .90] | [0.00, 0.60] | [−0.18, 0.17] | No | No |
| Rare content words | .50 [.27, .70] | .70 [.44, .90] | [−0.48, −0.02] | [−0.25, 0.15] | No | No |
| Mean word frequency | .59 [.36, .78] | .84 [.72, .93] | [0.20, 0.61] | [−0.10, 0.27] | No | No |
| Hapax legomena ratio | .76 [.66, .85] | .77 [.71, .83] | [−0.42, −0.08] | [−0.21, 0.13] | No | No |
| General-purpose verbs | .50 [.32, .70] | .70 [.58, .80] | [0.10, 0.59] | [0.04, 0.42] | No | No |
| Irregular-verb ratio | .65 [.49, .77] | .58 [.41, .71] | [−0.10, 0.32] | [0.08, 0.51] | No | No |
| Monosemous-word ratio | .24 [.03, .49] | .58 [.41, .73] | [−0.16, 0.56] | [−0.26, 0.11] | Yes | No |
| Senses per word | .65 [.51, .76] | .77 [.67, .84] | [0.05, 0.49] | [−0.07, 0.31] | No | No |
| Hyponym ratio | .34 [.08, .57] | .64 [.52, .74] | [−0.13, 0.45] | [−0.13, 0.27] | Yes | No |
| Familiarity (Glasgow) | .31 [.06, .52] | .39 [.22, .55] | [0.47, 1.11] | [0.10, 0.65] | No | No |
| Concreteness (Glasgow) | .61 [.46, .73] | .41 [.21, .61] | [0.08, 0.41] | [−0.12, 0.39] | No | No |
| Imageability (Glasgow) | .60 [.45, .73] | .43 [.29, .57] | [0.09, 0.42] | [−0.07, 0.42] | No | No |
| Age of acquisition (Glasgow) | .59 [.46, .69] | .34 [.17, .52] | [−0.52, −0.19] | [−0.67, −0.06] | No | No |
| Arousal (Glasgow) | .44 [.25, .59] | .79 [.25, .91] | [−0.02, 0.52] | [−0.07, 0.33] | No | No |
| Valence (Glasgow) | .51 [.34, .65] | .57 [.19, .78] | [0.13, 0.59] | [−0.24, 0.20] | No | No |
| Dominance (Glasgow) | .53 [.31, .72] | .68 [.53, .78] | [0.00, 0.42] | [−0.43, −0.05] | No | No |
| Semantic size (Glasgow) | .48 [.22, .67] | .77 [.55, .88] | [−0.22, 0.20] | [−0.10, 0.29] | Yes | Yes |
| Gender association (Glasgow) | .33 [.04, .60] | .46 [.17, .65] | [−0.93, −0.31] | [−0.84, −0.32] | No | No |
| Connectives per word | .42 [−.03, .83] | .76 [.68, .84] | [0.65, 1.15] | [0.21, 0.60] | No | No |
| Connectives per utterance | .36 [.02, .73] | .87 [.82, .92] | [0.39, 0.94] | [0.19, 0.55] | No | No |
| Argumentative connectives per word | .60 [.45, .72] | .63 [.49, .75] | [−0.11, 0.36] | [−0.09, 0.30] | Yes | No |
| Argumentative connectives/utterance | .65 [.53, .74] | .72 [.60, .81] | [−0.22, 0.23] | [−0.03, 0.35] | Yes | No |
| Sentiment (TextBlob) | .27 [.11, .45] | .53 [.31, .70] | [0.06, 0.72] | [−0.40, 0.05] | No | No |
| Sentiment (VADER) | .00 [−.01, .12] | .41 [.11, .68] | [−0.75, 0.44] | [−0.27, 0.25] | Yes | No |
| Sentiment (SentiWordNet) | .57 [.37, .81] | .53 [.42, .66] | [0.35, 0.77] | [−0.14, 0.27] | No | No |
| Gunning Fog | .53 [.35, .74] | .91 [.87, .94] | [−0.51, −0.02] | [0.09, 0.41] | No | No |
| Spache | .70 [.56, .80] | .62 [.46, .77] | [−0.72, −0.28] | [−0.31, 0.09] | No | No |
| Dale–Chall | .51 [.24, .83] | .92 [.87, .96] | [−1.30, −0.83] | [−0.58, −0.24] | No | No |

*Note.* ICC = ICC(2,1), first versus second session (controls *n* = 111, PWA *n* = 181), speaker-bootstrap 95% CI. Corrected = 90% CI of the sex difference divided by the square root of the group’s ICC (ICC < .10 set to .10). Equivalent = 90% CI within ±0.30 in both groups. The Über index’s observed lower bound rounds to 0.00 from a small negative value, so its reliability-corrected interval is [−0.01, 0.30]. The 292 speakers with a repeat session (111 controls, 181 PWA) are a subset of the 333 with more than one session; 41 were excluded during eligibility filtering.

**Table S5.**
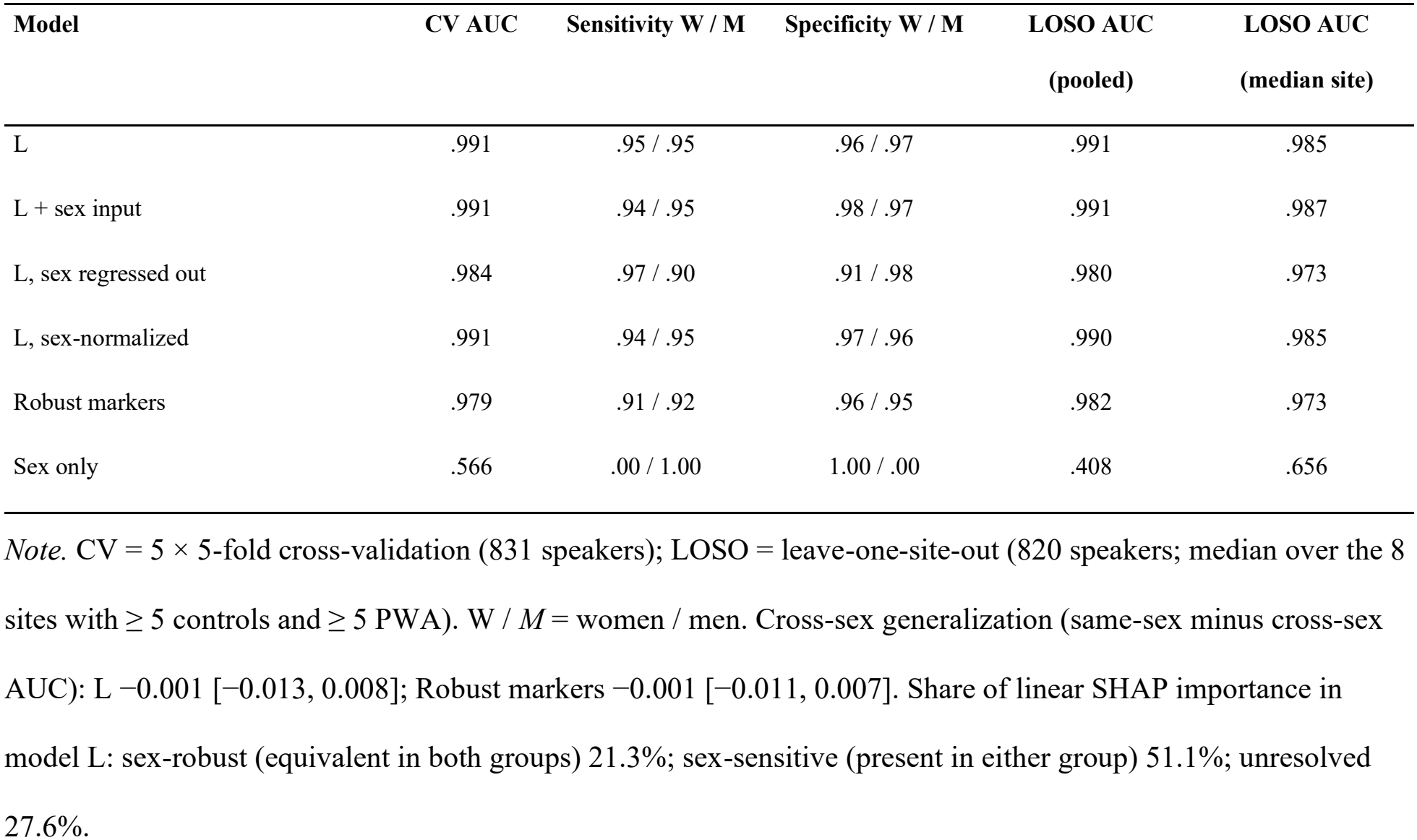
Lexical Aphasia Classifiers: Cross-Validation, Leave-One-Site-Out Prediction, and Feature Contributions.

| **Model** | **CV AUC** | **Sensitivity W / M** | **Specificity W / M** | **LOSO AUC (pooled)** | **LOSO AUC (median site)** |
|---|---|---|---|---|---|
| L | .991 | .95 / .95 | .96 / .97 | .991 | .985 |
| L + sex input | .991 | .94 / .95 | .98 / .97 | .991 | .987 |
| L, sex regressed out | .984 | .97 / .90 | .91 / .98 | .980 | .973 |
| L, sex-normalized | .991 | .94 / .95 | .97 / .96 | .990 | .985 |
| Robust markers | .979 | .91 / .92 | .96 / .95 | .982 | .973 |
| Sex only | .566 | .00 / 1.00 | 1.00 / .00 | .408 | .656 |

*Note.* CV = 5 × 5-fold cross-validation (831 speakers); LOSO = leave-one-site-out (820 speakers; median over the 8 sites with ≥ 5 controls and ≥ 5 PWA). W / *M* = women / men. Cross-sex generalization (same-sex minus cross-sex AUC): L −0.001 [−0.013, 0.008]; Robust markers −0.001 [−0.011, 0.007]. Share of linear SHAP importance in model L: sex-robust (equivalent in both groups) 21.3%; sex-sensitive (present in either group) 51.1%; unresolved 27.6%.

**Table S6.** Transformer Embeddings: Aphasia Classification by Handling of Sex, and Sex Decoding.

| **Representation** | **AUC, no sex** | **AUC, + sex** | **AUC, normalized** | **Sex AUC, controls** | **Sex AUC, PWA** |
|---|---|---|---|---|---|
| Lexical | .990 | .989 | .990 | .76 [.72, .82] | .66 [.62, .72] |
| BERT | .991 | .992 | .993 | .86 [.83, .90] | .78 [.75, .84] |
| MPNet | .996 | .996 | .996 | .81 [.78, .87] | .71 [.68, .78] |
| BERT + lexical | .994 | .995 | .994 | .87 [.84, .91] | .79 [.75, .84] |
| MPNet + lexical | .998 | .998 | .998 | .84 [.81, .89] | .74 [.70, .80] |

*Note.* Frozen BERT-base-uncased (BERT) and all-mpnet-base-v2 (MPNet) embeddings; L2-penalized logistic regression with inner-CV tuning; 5 × 5-fold CV on the same 831 speakers. Sex AUC = cross-validated decoding of sex within each group (age and log token count removed), with bootstrap 95% CI.

**Table S7.** External Validation in the Delaware Corpus (Shared Tasks): Sex Effects, Norm Calibration, and Reliability.

| **Feature** | **d main** | **d AphasiaBank (shared tasks)** | **d Delaware [95% CI]** | **\|Gap\| pooled** | **\|Gap\| sex** | **ICC Delaware [95% CI]** |
|---|---|---|---|---|---|---|
| Lexical density (LD1) | 0.03 | 0.11 | 0.15 [−0.30, 0.59] | 0.18 | 0.11 | 0.29 [0.04, 0.55] |
| Lexical density (LD2) | −0.23 | −0.05 | −0.14 [−0.63, 0.35] | 0.10 | 0.05 | 0.43 [0.13, 0.68] |
| Function-word index | 0.49 | 0.36 | 0.72 [0.26, 1.17] | 0.69 | 0.27 | 0.47 [0.20, 0.69] |
| Adjective ratio | −0.01 | −0.07 | 0.00 [−0.41, 0.41] | 0.03 | 0.00 | 0.57 [0.42, 0.69] |
| Noun ratio | −0.35 | −0.11 | −0.35 [−0.80, 0.10] | 0.25 | 0.02 | 0.39 [0.11, 0.62] |
| Verb ratio | 0.36 | 0.36 | 0.46 [0.05, 0.87] | 0.34 | 0.02 | 0.55 [0.27, 0.74] |
| Preposition ratio | −0.48 | −0.32 | −0.52 [−0.94, −0.10] | 0.52 | 0.22 | 0.58 [0.31, 0.75] |
| Adverb ratio | 0.22 | 0.02 | 0.35 [−0.08, 0.78] | 0.33 | 0.15 | 0.31 [−0.09, 0.58] |
| Noun–verb ratio | −0.52 | −0.29 | −0.52 [−0.92, −0.11] | 0.34 | 0.06 | 0.48 [0.26, 0.66] |
| Adjective–noun ratio | 0.18 | 0.00 | 0.14 [−0.28, 0.55] | 0.08 | 0.02 | 0.57 [0.32, 0.77] |
| Number of different words | −0.02 | 0.06 | −0.10 [−0.60, 0.40] | 0.06 | 0.23 | 0.80 [0.65, 0.89] |
| Type–token ratio | −0.18 | −0.21 | −0.17 [−0.69, 0.34] | 0.26 | 0.00 | 0.79 [0.59, 0.87] |
| Guiraud’s index | −0.10 | 0.02 | −0.06 [−0.54, 0.42] | 0.04 | 0.16 | 0.77 [0.65, 0.85] |
| MATTR (10-word) | 0.13 | 0.07 | 0.11 [−0.34, 0.57] | 0.06 | 0.09 | 0.42 [0.15, 0.63] |
| MATTR (adaptive) | −0.11 | −0.17 | −0.11 [−0.62, 0.40] | 0.18 | 0.06 | 0.81 [0.65, 0.87] |
| MTLD | −0.10 | −0.14 | −0.04 [−0.46, 0.38] | 0.09 | 0.00 | .35 [.12, .56] |
| HD-D | −0.06 | −0.20 | 0.04 [−0.37, 0.45] | 0.01 | 0.10 | 0.56 [0.28, 0.74] |
| Herdan’s C | −0.23 | −0.20 | −0.18 [−0.65, 0.29] | 0.27 | 0.04 | 0.73 [0.51, 0.85] |
| Brunet’s W | 0.24 | 0.19 | 0.19 [−0.30, 0.68] | 0.27 | 0.04 | 0.77 [0.56, 0.87] |
| Über index | 0.09 | 0.14 | 0.08 [−0.43, 0.60] | 0.14 | 0.09 | 0.82 [0.66, 0.89] |
| Yule’s K | 0.03 | 0.25 | 0.04 [−0.40, 0.47] | 0.08 | 0.13 | 0.55 [0.29, 0.74] |
| Sichel’s S | −0.08 | −0.06 | 0.03 [−0.43, 0.50] | 0.05 | 0.01 | 0.03 [−0.22, 0.26] |
| Maas index | 0.16 | 0.15 | 0.10 [−0.37, 0.57] | 0.17 | 0.04 | 0.76 [0.56, 0.87] |
| Honoré’s R | −0.07 | 0.06 | −0.11 [−0.60, 0.39] | 0.09 | 0.19 | 0.70 [0.50, 0.81] |
| Honoré’s R (variant) | −0.25 | −0.12 | −0.25 [−0.72, 0.21] | 0.34 | 0.13 | 0.61 [0.39, 0.75] |
| Entropy | 0.00 | 0.02 | 0.10 [−0.40, 0.59] | 0.09 | 0.03 | 0.79 [0.65, 0.87] |
| Bigram TTR | −0.12 | −0.19 | −0.10 [−0.54, 0.34] | 0.18 | 0.05 | 0.64 [0.35, 0.79] |
| Bigram Guiraud | 0.03 | 0.07 | −0.04 [−0.55, 0.47] | 0.00 | 0.19 | 0.80 [0.66, 0.88] |
| Trigram TTR | −0.04 | −0.08 | −0.09 [−0.46, 0.27] | 0.13 | 0.03 | 0.45 [0.09, 0.68] |
| Trigram Guiraud | 0.03 | 0.09 | −0.04 [−0.55, 0.46] | 0.00 | 0.20 | 0.81 [0.66, 0.89] |
| Four-gram TTR | −0.04 | −0.02 | −0.20 [−0.54, 0.13] | 0.20 | 0.20 | 0.15 [−0.17, 0.42] |
| Four-gram Guiraud | 0.03 | 0.08 | −0.05 [−0.55, 0.46] | 0.00 | 0.20 | 0.81 [0.65, 0.89] |
| Wu–Palmer similarity | 0.00 | −0.10 | −0.19 [−0.65, 0.27] | 0.17 | 0.11 | 0.05 [−0.28, 0.37] |
| Path similarity | 0.03 | −0.15 | −0.15 [−0.62, 0.32] | 0.09 | 0.00 | 0.17 [−0.07, 0.40] |
| Leacock–Chodorow similarity | −0.11 | −0.20 | −0.17 [−0.66, 0.32] | 0.15 | 0.02 | 0.39 [0.07, 0.65] |
| GloVe-50 similarity | 0.08 | −0.22 | 0.07 [−0.35, 0.48] | 0.06 | 0.22 | 0.38 [0.11, 0.60] |
| GloVe-100 similarity | 0.08 | −0.21 | 0.11 [−0.30, 0.52] | 0.11 | 0.27 | 0.39 [0.11, 0.61] |
| GloVe-200 similarity | 0.08 | −0.22 | 0.10 [−0.30, 0.51] | 0.09 | 0.24 | 0.42 [0.16, 0.64] |
| GloVe-300 similarity | 0.11 | −0.17 | 0.12 [−0.28, 0.53] | 0.12 | 0.21 | 0.47 [0.19, 0.67] |
| word2vec similarity | 0.22 | 0.10 | 0.19 [−0.25, 0.62] | 0.17 | 0.04 | 0.71 [0.47, 0.84] |
| Pointwise mutual information | 0.18 | −0.02 | −0.38 [−0.82, 0.07] | 0.39 | 0.26 | 0.44 [0.17, 0.65] |
| Rare content words | −0.17 | −0.02 | −0.25 [−0.68, 0.18] | 0.23 | 0.09 | 0.41 [0.07, 0.67] |
| Mean word frequency | 0.31 | 0.07 | 0.30 [−0.13, 0.74] | 0.28 | 0.13 | 0.59 [0.33, 0.78] |
| Hapax legomena ratio | −0.22 | −0.21 | −0.24 [−0.75, 0.27] | 0.35 | 0.07 | 0.76 [0.55, 0.85] |
| General-purpose verbs | 0.24 | 0.21 | −0.01 [−0.38, 0.37] | 0.04 | 0.05 | 0.53 [0.29, 0.70] |
| Irregular-verb ratio | 0.09 | 0.02 | −0.29 [−0.67, 0.10] | 0.21 | 0.25 | 0.23 [−0.09, 0.53] |
| Monosemous-word ratio | 0.10 | 0.28 | −0.03 [−0.48, 0.41] | 0.01 | 0.48 | 0.49 [0.20, 0.67] |
| Senses per word | 0.22 | 0.25 | 0.14 [−0.29, 0.57] | 0.08 | 0.13 | 0.47 [0.25, 0.64] |
| Hyponym ratio | 0.09 | 0.08 | −0.06 [−0.53, 0.41] | 0.10 | 0.09 | 0.42 [0.17, 0.56] |
| Familiarity (Glasgow) | 0.44 | 0.18 | −0.17 [−0.66, 0.32] | 0.19 | 0.37 | 0.13 [−0.26, 0.37] |
| Concreteness (Glasgow) | 0.19 | 0.18 | 0.28 [−0.17, 0.73] | 0.21 | 0.17 | 0.41 [0.11, 0.61] |
| Imageability (Glasgow) | 0.20 | 0.21 | 0.31 [−0.12, 0.73] | 0.27 | 0.14 | 0.37 [0.11, 0.58] |
| Age of acquisition (Glasgow) | −0.27 | −0.20 | −0.09 [−0.58, 0.39] | 0.08 | 0.15 | 0.34 [0.10, 0.55] |
| Arousal (Glasgow) | 0.16 | 0.10 | 0.45 [0.07, 0.84] | 0.50 | 0.20 | 0.22 [−0.07, 0.47] |
| Valence (Glasgow) | 0.26 | 0.02 | 0.03 [−0.35, 0.41] | 0.08 | 0.16 | 0.26 [−0.04, 0.51] |
| Dominance (Glasgow) | 0.16 | 0.03 | 0.17 [−0.26, 0.60] | 0.17 | 0.05 | 0.59 [0.34, 0.75] |
| Semantic size (Glasgow) | 0.00 | −0.08 | 0.22 [−0.26, 0.70] | 0.21 | 0.07 | 0.36 [0.09, 0.56] |
| Gender association (Glasgow) | −0.36 | −0.10 | −0.30 [−0.67, 0.06] | 0.26 | 0.06 | 0.34 [−0.05, 0.59] |
| Connectives per word | 0.59 | 0.47 | 0.65 [0.21, 1.10] | 0.47 | 0.16 | 0.65 [0.41, 0.80] |
| Connectives per utterance | 0.40 | 0.29 | 0.17 [−0.31, 0.65] | 0.13 | 0.26 | 0.39 [0.07, 0.65] |
| Argumentative connectives per word | 0.10 | −0.02 | 0.28 [−0.12, 0.68] | 0.21 | 0.22 | 0.37 [−0.03, 0.65] |
| Argumentative connectives/utterance | 0.01 | −0.11 | 0.11 [−0.30, 0.51] | 0.06 | 0.17 | 0.36 [0.00, 0.63] |
| Sentiment (TextBlob) | 0.20 | 0.15 | 0.08 [−0.29, 0.46] | 0.06 | 0.11 | 0.27 [−0.03, 0.44] |
| Sentiment (VADER) | −0.05 | −0.01 | 0.07 [−0.32, 0.45] | 0.05 | 0.00 | 0.08 [−0.05, 0.42] |
| Sentiment (SentiWordNet) | 0.42 | 0.31 | 0.35 [−0.04, 0.73] | 0.40 | 0.12 | 0.15 [−0.13, 0.39] |
| Gunning Fog | −0.19 | −0.08 | −0.56 [−0.99, −0.13] | 0.48 | 0.48 | 0.76 [0.58, 0.88] |
| Spache | −0.42 | −0.24 | −0.70 [−1.10, −0.30] | 0.63 | 0.47 | 0.69 [0.44, 0.82] |
| Dale–Chall | −0.76 | −0.45 | −0.69 [−1.14, −0.25] | 0.52 | 0.01 | 0.63 [0.39, 0.77] |

*Note.* *d* = age-adjusted female − male difference in controls: main AphasiaBank analysis (all tasks), AphasiaBank controls restricted to the shared tasks (*n* = 332, site-adjusted), and Delaware controls (*n* = 143; 113 women, 30 men; aged 60–88). |Gap| = absolute difference between the mean z scores of Delaware women and men under pooled or sex-specific age-regression norms built from AphasiaBank controls. ICC = ICC(2,1) between two Delaware sessions 1–4 years apart (*n* = 36), speaker-bootstrap 95% CI. Shared tasks = Cat Rescue, Cinderella, peanut-butter-and-jelly sandwich.

**Table S8.** Sex Effects on Domain Composites and Sex × Aphasia Interactions.

| **Domain** | **Controls** | **All PWA** | **Anomic** | **Broca’s** | **Conduction** | **Interaction d (q)** | **Type-adjusted d (q)** |
|---|---|---|---|---|---|---|---|
| Lexical density | 0.61 | 0.37 | 0.21 | 0.28 | 0.13 | 0.39 (.025) | 0.27 (.088) |
| Lexical diversity | −0.04 | 0.25 | 0.06 | 0.25 | 0.11 | 0.32 (.026) | 0.27 (.088) |
| Semantic association | −0.04 | −0.08 | −0.33 | 0.12 | 0.06 | −0.10 (.650) | −0.02 (.880) |
| Lexical sophistication | 0.30 | 0.09 | 0.03 | 0.01 | −0.32 | 0.00 (.981) | −0.09 (.691) |
| Lexical specificity | 0.18 | 0.10 | 0.22 | −0.01 | −0.17 | 0.04 (.912) | −0.04 (.880) |
| Psycholinguistic | 0.23 | 0.00 | 0.38 | 0.09 | 0.02 | −0.12 (.650) | −0.09 (.691) |
| Connectives, sentiment, readability | 0.53 | 0.40 | 0.17 | 0.39 | −0.03 | 0.33 (.037) | 0.21 (.174) |

*Note.* Columns 2–6: sex effect d (female − male) on the first-principal-component composite of each domain (control-standardized features). Interaction: all PWA versus controls; type-adjusted: the same model with WAB subtype indicators for PWA. No phenotype-versus-control interaction was significant (all *q* ≥ .34).

**Figure S1.**
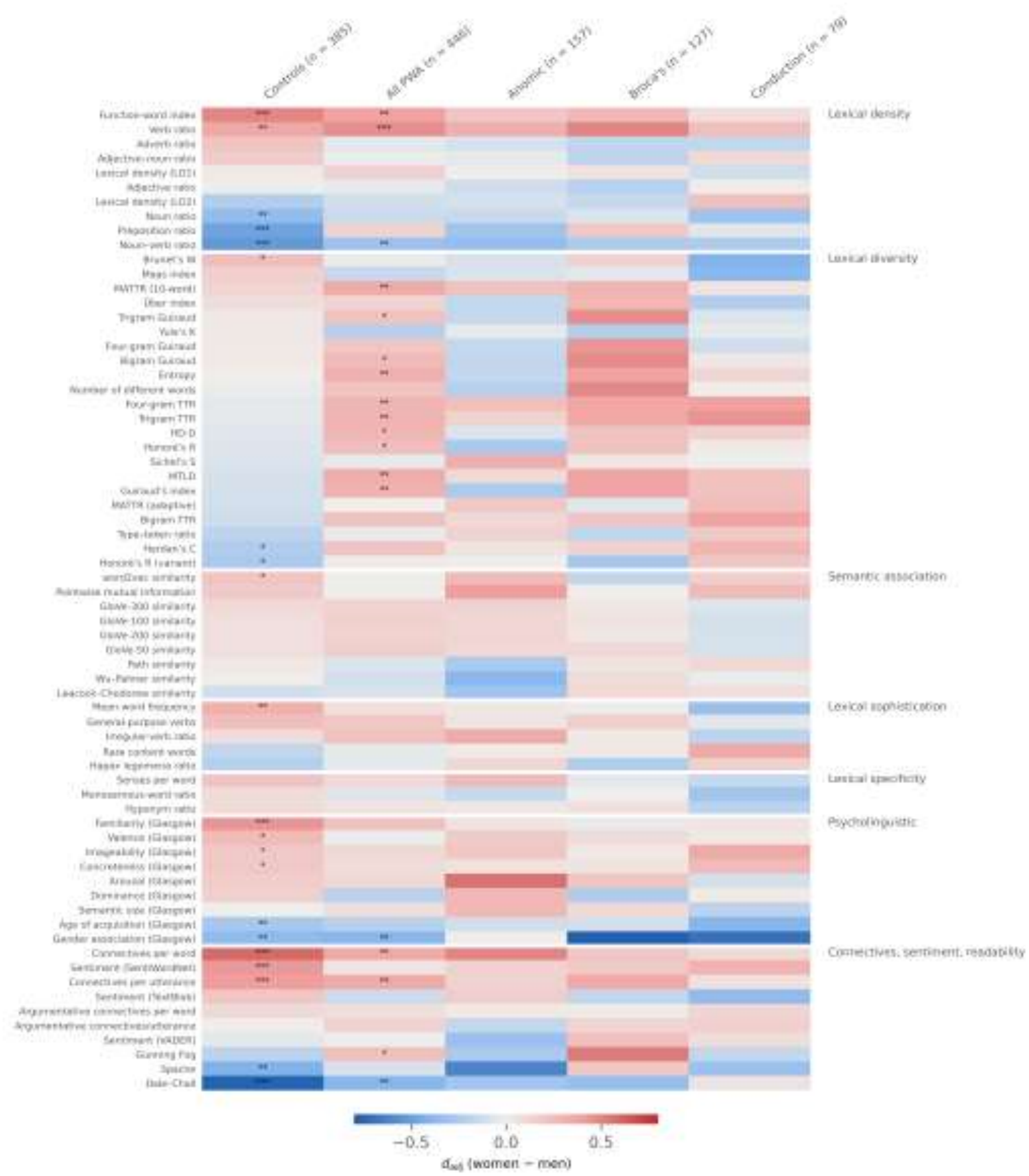
Sex effects on all 68 features by group and phenotype. *Note.* Age- and site-adjusted female − male differences (*d*_adj_); red = higher in women, blue = higher in men. Asterisks mark FDR *q* < .05 (*), < .01 (**), < .001 (***). Features are grouped by domain.

**Figure S2.**
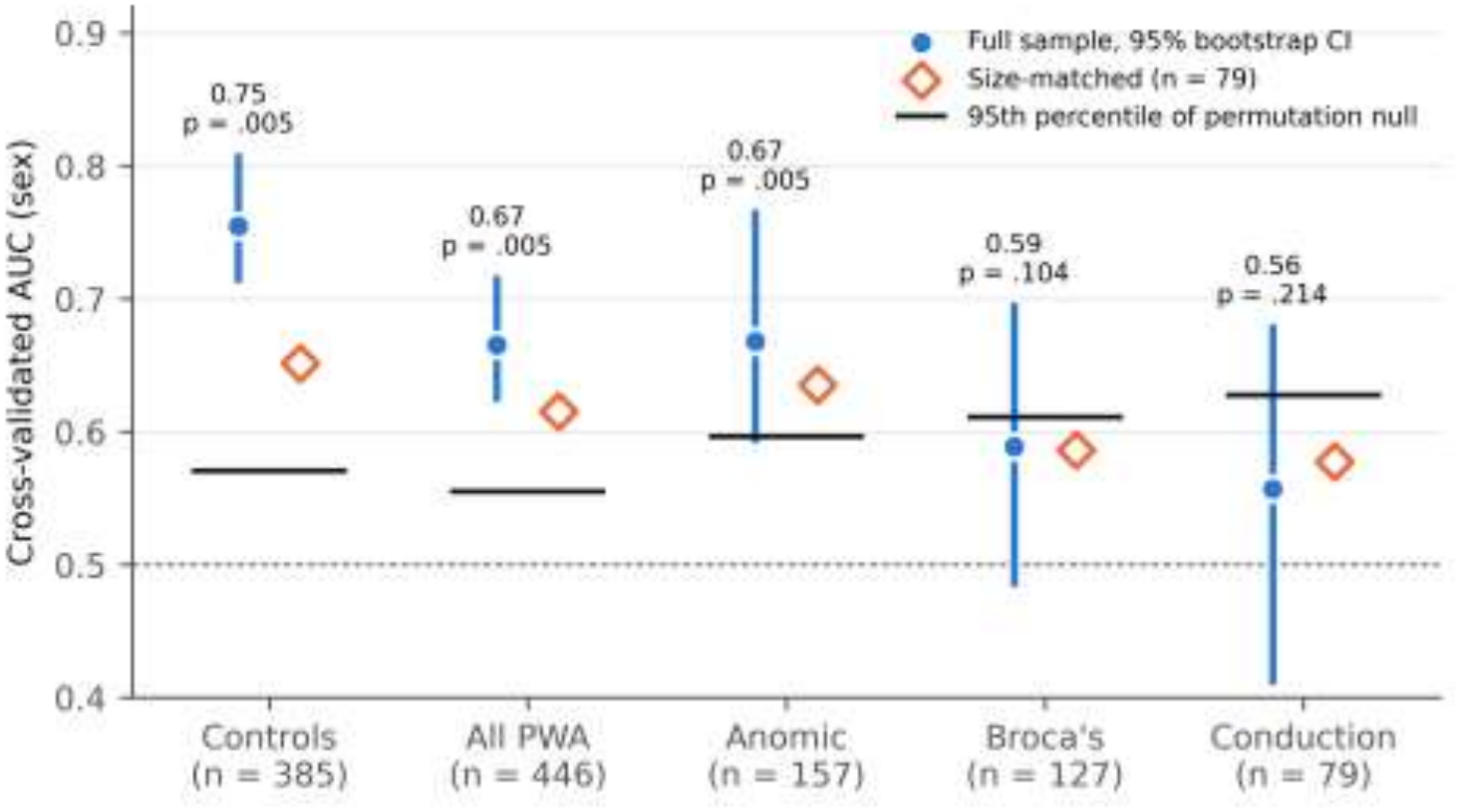
Decoding sex from the 68 lexical features. *Note.* Cross-validated AUC (ridge logistic regression, 5-fold × 5; age and log token count removed within training folds) with 95% bootstrap CIs, AUC after subsampling every group to *n* = 79 (diamonds), and the 95th percentile of the permutation null (black lines; 200 permutations). The dotted line marks chance.

**Figure S3.**
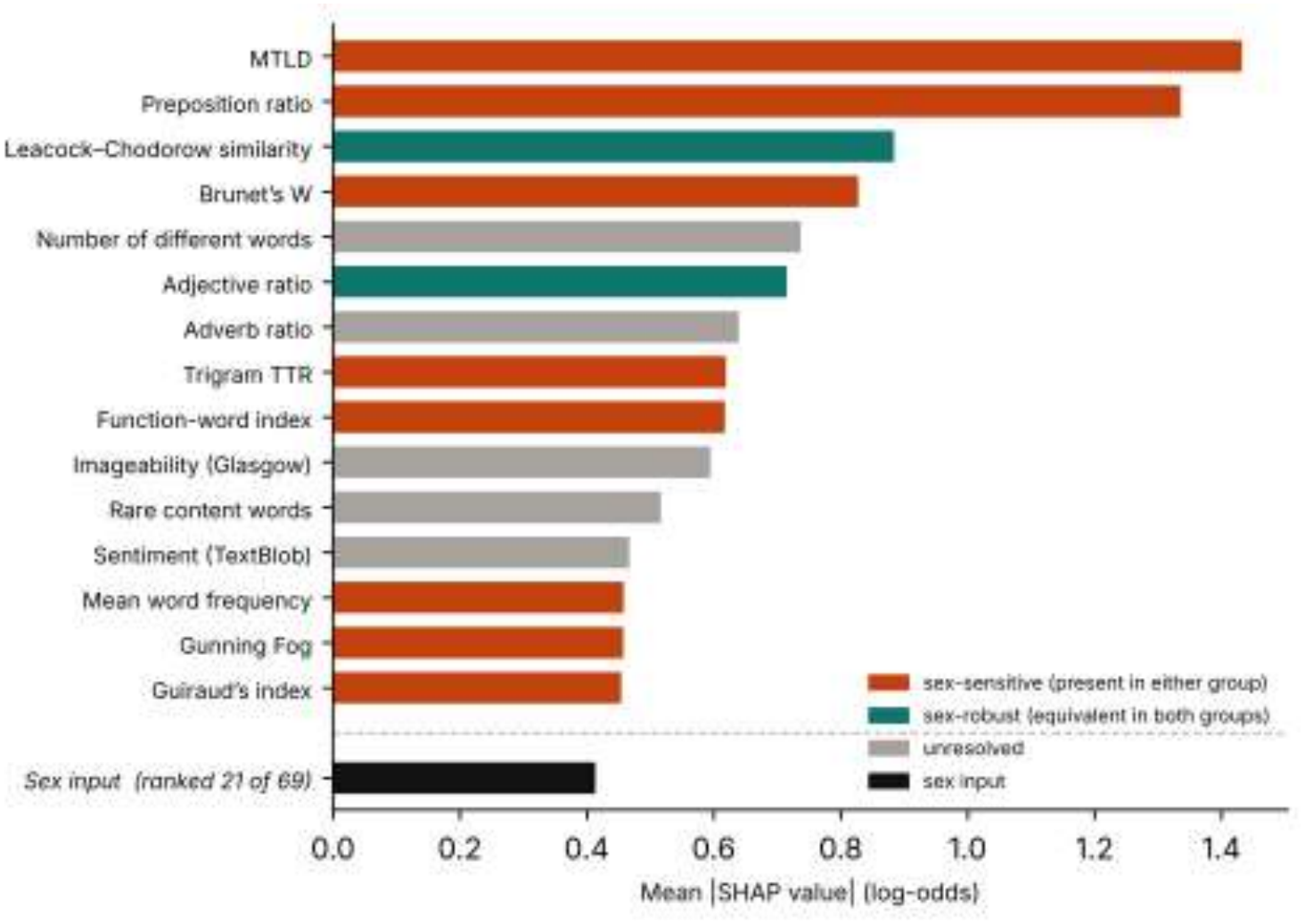
Feature contributions to the lexical aphasia classifier. *Note.* Mean absolute linear SHAP values (coefficient × deviation from the mean) for the 15 most important inputs of the model with all features plus a sex input, together with the sex input itself (ranked 21st of 69 inputs), colored by the feature’s sex classification.

**Figure S4.**
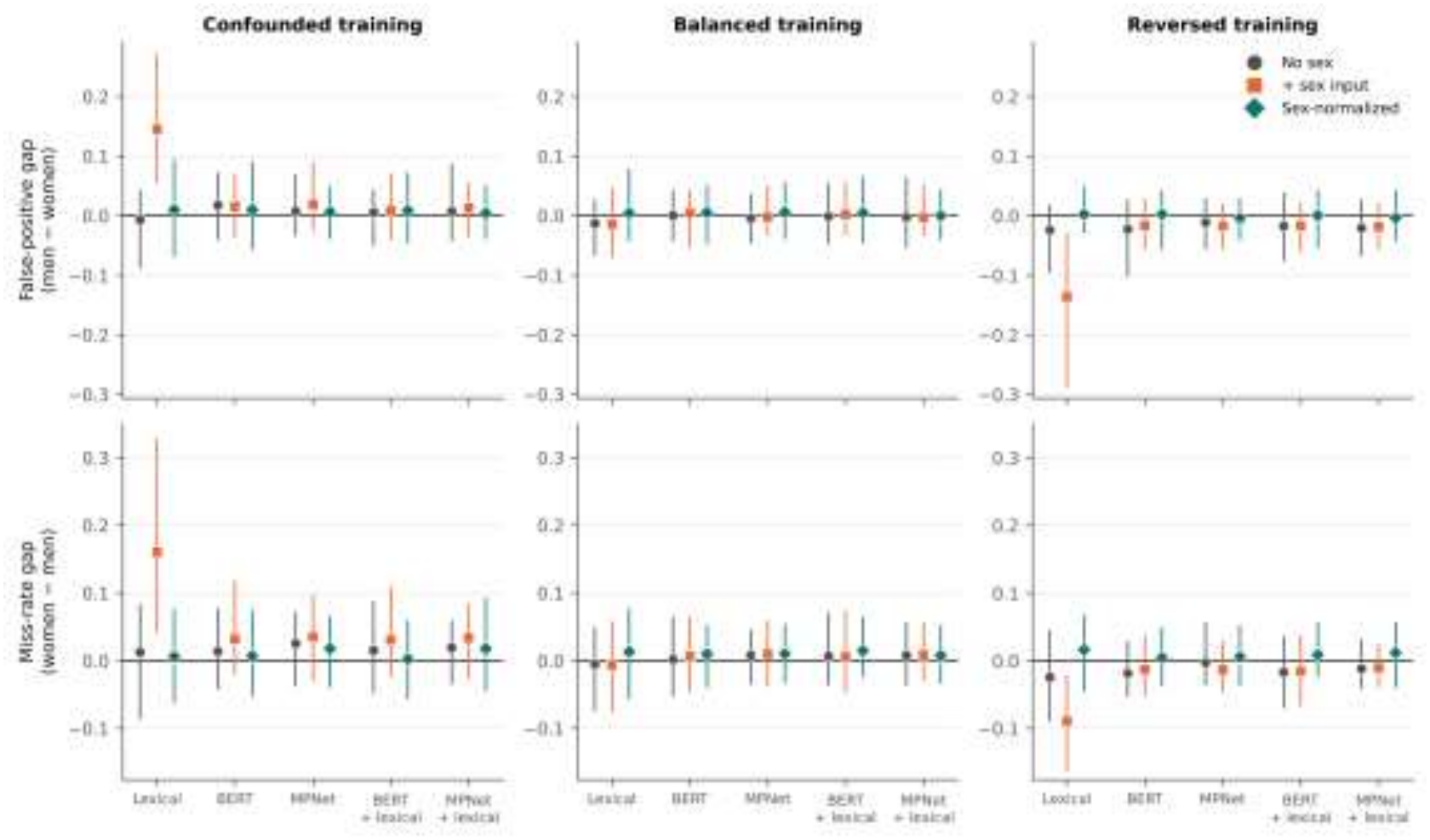
Sex-specific error gaps for lexical, transformer, and hybrid classifiers after training with different sex composition. *Note.* False-positive gap (men − women, controls) and miss-rate gap (women − men, PWA) with 2.5–97.5 percentiles over 50 repetitions, for each representation without sex, with a sex input, and sex-normalized.

**Figure S5.**
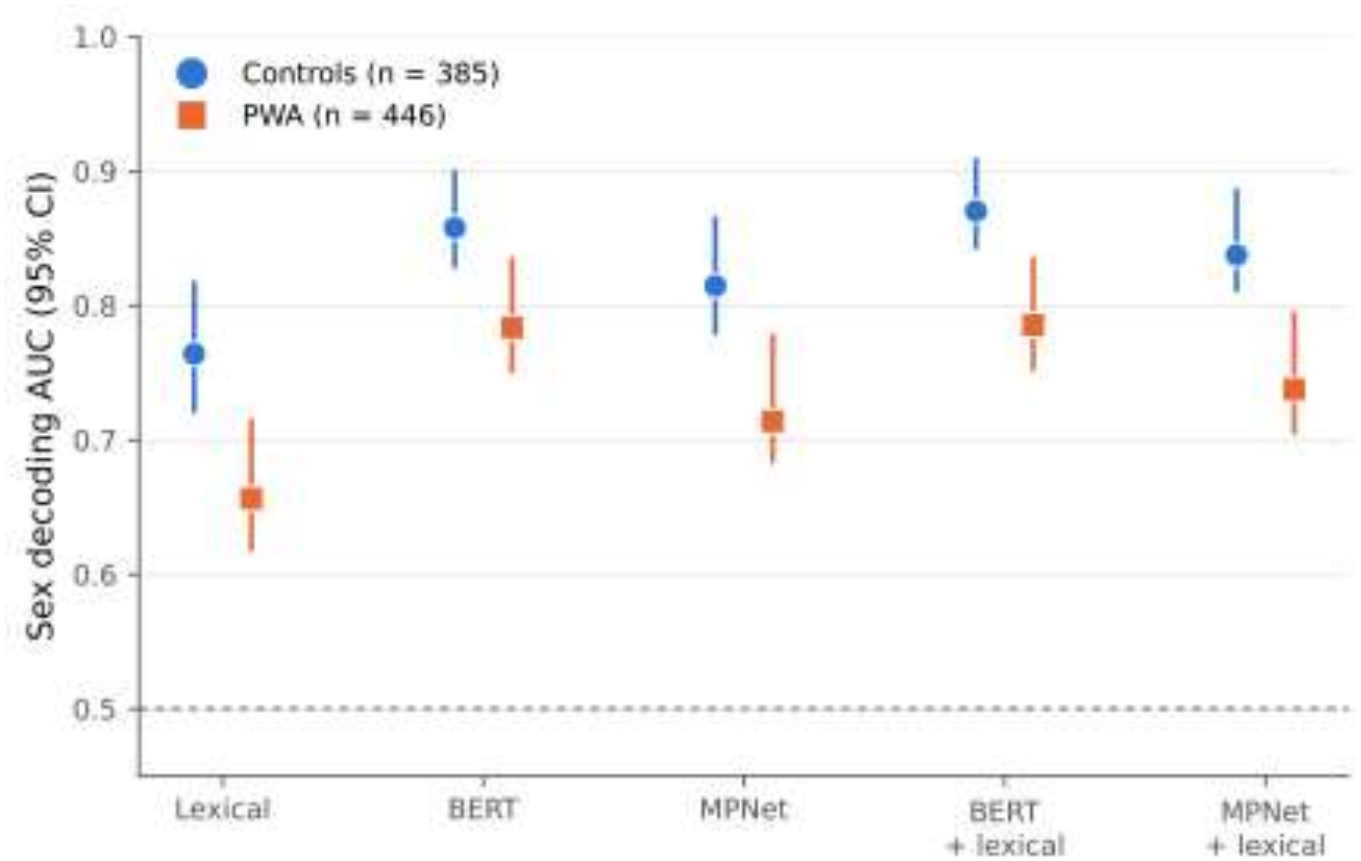
Sex information carried by each representation. *Note.* Cross-validated AUC for decoding sex within controls and within PWA (age and log token count removed), with bootstrap 95% CIs. The dashed line marks chance.

## References

Alyahya, R. S. W., Halai, A. D., Conroy, P., & Lambon Ralph, M. A. (2020). A unified model of post-stroke language deficits including discourse production and their neural correlates. Brain, 143(5), 1541–1554. 10.1093/brain/awaa074

Argamon, S., Koppel, M., Fine, J., & Shimoni, A. R. (2003). Gender, genre, and writing style in formal written texts. Text, 23(3), 321–346. 10.1515/text.2003.014

Basso, A., Capitani, E., & Moraschini, S. (1982). Sex differences in recovery from aphasia. Cortex, 18(3), 469–475. 10.1016/S0010-9452(82)80044-0

Beasley, T. M., Erickson, S., & Allison, D. B. (2009). Rank-based inverse normal transformations are increasingly used, but are they merited? Behavior Genetics, 39(5), 580–595. 10.1007/s10519-009-9281-0

Benjamini, Y., & Hochberg, Y. (1995). Controlling the false discovery rate: A practical and powerful approach to multiple testing. Journal of the Royal Statistical Society: Series B (Methodological), 57(1), 289–300. 10.1111/j.2517-6161.1995.tb02031.x

Binder, J. R., Desai, R. H., Graves, W. W., & Conant, L. L. (2009). Where is the semantic system? A critical review and meta-analysis of 120 functional neuroimaging studies. Cerebral Cortex, 19(12), 2767–2796. 10.1093/cercor/bhp055

Bird, S., Klein, E., & Loper, E. (2009). Natural language processing with Python. O’Reilly Media.

Bonkhoff, A. K., Schirmer, M. D., Bretzner, M., Hong, S., Regenhardt, R. W., Brudfors, M., Donahue, K. L., Nardin, M. J., Dalca, A. V., Giese, A.-K., Etherton, M. R., Hancock, B. L., Mocking, S. J. T., McIntosh, E. C., Attia, J., Benavente, O. R., Bevan, S., Cole, J. W., Donatti, A., … Rost, N. S. (2021). Outcome after acute ischemic stroke is linked to sex-specific lesion patterns. Nature Communications, 12(1), 3289. 10.1038/s41467-021-23492-3

Bryant, L., Ferguson, A., & Spencer, E. (2016). Linguistic analysis of discourse in aphasia: A review of the literature. Clinical Linguistics & Phonetics, 30(7), 489–518. 10.3109/02699206.2016.1145740

Burke, D. M., & Shafto, M. A. (2004). Aging and language production. Current Directions in Psychological Science, 13(1), 21–24. 10.1111/j.0963-7214.2004.01301006.x

Burman, D. D., Bitan, T., & Booth, J. R. (2008). Sex differences in neural processing of language among children. Neuropsychologia, 46(5), 1349–1362. 10.1016/j.neuropsychologia.2007.12.021

Cohen, J. (1988). Statistical power analysis for the behavioral sciences (2nd ed.). Lawrence Erlbaum Associates.

Coltheart, M. (1981). The MRC psycholinguistic database. The Quarterly Journal of Experimental Psychology Section A, 33(4), 497–505. 10.1080/14640748108400805

Dalton, S. G., & Richardson, J. D. (2015). Core-lexicon and main-concept production during picture-sequence description in adults without brain damage and adults with aphasia. American Journal of Speech-Language Pathology, 24(4), S923–S938. 10.1044/2015_AJSLP-14-0161

Devlin, J., Chang, M.-W., Lee, K., & Toutanova, K. (2019). BERT: Pre-training of deep bidirectional transformers for language understanding. In Proceedings of the 2019 Conference of the North American Chapter of the Association for Computational Linguistics: Human Language Technologies (Vol. 1, pp. 4171–4186). Association for Computational Linguistics. 10.18653/v1/N19-1423

Eliot, L., Ahmed, A., Khan, H., & Patel, J. (2021). Dump the “dimorphism”: Comprehensive synthesis of human brain studies reveals few male-female differences beyond size. Neuroscience and Biobehavioral Reviews, 125, 667–697. 10.1016/j.neubiorev.2021.02.026

Engelter, S. T., Gostynski, M., Papa, S., Frei, M., Born, C., Ajdacic-Gross, V., Gutzwiller, F., & Lyrer, P. A. (2006). Epidemiology of aphasia attributable to first ischemic stroke: Incidence, severity, fluency, etiology, and thrombolysis. Stroke, 37(6), 1379–1384. 10.1161/01.STR.0000221815.64093.8c

Fergadiotis, G., Wright, H. H., & Capilouto, G. J. (2011). Productive vocabulary across discourse types. Aphasiology, 25(10), 1261–1278. 10.1080/02687038.2011.606974

Forbes, M. M., Fromm, D., & MacWhinney, B. (2012). AphasiaBank: A resource for clinicians. Seminars in Speech and Language, 33(3), 217–222. 10.1055/s-0032-1320041

Fraser, K. C., Meltzer, J. A., & Rudzicz, F. (2016). Linguistic features identify Alzheimer’s disease in narrative speech. Journal of Alzheimer’s Disease, 49(2), 407–422. 10.3233/JAD-150520

Fridriksson, J., den Ouden, D.-B., Hillis, A. E., Hickok, G., Rorden, C., Basilakos, A., Yourganov, G., & Bonilha, L. (2018). Anatomy of aphasia revisited. Brain, 141(3), 848–862. 10.1093/brain/awx363

Fromm, D., Forbes, M., Holland, A., Dalton, S. G., Richardson, J., & MacWhinney, B. (2017). Discourse characteristics in aphasia beyond the Western Aphasia Battery cutoff. American Journal of Speech-Language Pathology, 26(3), 762–768. 10.1044/2016_AJSLP-16-0071

Frost, J. A., Binder, J. R., Springer, J. A., Hammeke, T. A., Bellgowan, P. S. F., Rao, S. M., & Cox, R. W. (1999). Language processing is strongly left lateralized in both sexes: Evidence from functional MRI. Brain, 122(2), 199–208. 10.1093/brain/122.2.199

Geirhos, R., Jacobsen, J.-H., Michaelis, C., Zemel, R., Brendel, W., Bethge, M., & Wichmann, F. A. (2020). Shortcut learning in deep neural networks. Nature Machine Intelligence, 2(11), 665–673. 10.1038/s42256-020-00257-z

Gelman, A., & Stern, H. (2006). The difference between “significant” and “not significant” is not itself statistically significant. The American Statistician, 60(4), 328–331. 10.1198/000313006X152649

Hartshorne, J. K., & Ullman, M. T. (2006). Why girls say ‘holded’ more than boys. Developmental Science, 9(1), 21–32. 10.1111/j.1467-7687.2005.00459.x

Heidari, S., Babor, T. F., De Castro, P., Tort, S., & Curno, M. (2016). Sex and Gender Equity in Research: Rationale for the SAGER guidelines and recommended use. Research Integrity and Peer Review, 1, 2. 10.1186/s41073-016-0007-6

Hickok, G., & Poeppel, D. (2007). The cortical organization of speech processing. Nature Reviews Neuroscience, 8(5), 393–402. 10.1038/nrn2113

Hier, D. B., Yoon, W. B., Mohr, J. P., Price, T. R., & Wolf, P. A. (1994). Gender and aphasia in the Stroke Data Bank. Brain and Language, 47(1), 155–167. 10.1006/brln.1994.1046

Hirnstein, M., Hugdahl, K., & Hausmann, M. (2019). Cognitive sex differences and hemispheric asymmetry: A critical review of 40 years of research. Laterality, 24(2), 204–252. 10.1080/1357650X.2018.1497044

Hirnstein, M., Stuebs, J., Moè, A., & Hausmann, M. (2023). Sex differences in verbal fluency and verbal-episodic memory: A meta-analysis. Perspectives on Psychological Science, 18(1), 67–90. 10.1177/17456916221082116

Honnibal, M., Montani, I., Van Landeghem, S., & Boyd, A. (2020). spaCy: Industrial-strength natural language processing in Python [Computer software]. 10.5281/zenodo.1212303

Hyde, J. S. (2005). The gender similarities hypothesis. American Psychologist, 60(6), 581–592. 10.1037/0003-066X.60.6.581

Joel, D., Berman, Z., Tavor, I., Wexler, N., Gaber, O., Stein, Y., Shefi, N., Pool, J., Urchs, S., Margulies, D. S., Liem, F., Hänggi, J., Jäncke, L., & Assaf, Y. (2015). Sex beyond the genitalia: The human brain mosaic. Proceedings of the National Academy of Sciences, 112(50), 15468–15473. 10.1073/pnas.1509654112

Jolliffe, I. T., & Cadima, J. (2016). Principal component analysis: A review and recent developments. Philosophical Transactions of the Royal Society A, 374(2065), 20150202. 10.1098/rsta.2015.0202

Kaufman, S., Rosset, S., Perlich, C., & Stitelman, O. (2012). Leakage in data mining: Formulation, detection, and avoidance. ACM Transactions on Knowledge Discovery from Data, 6(4), 15:1–15:21. 10.1145/2382577.2382579

Kernbach, J. M., Hartwigsen, G., Lim, J.-S., Bae, H.-J., Yu, K.-H., Schlaug, G., Bonkhoff, A., Rost, N. S., & Bzdok, D. (2023). Bayesian stroke modeling details sex biases in the white matter substrates of aphasia. Communications Biology, 6, 354. 10.1038/s42003-023-04733-1

Kertesz, A. (2007). Western Aphasia Battery–Revised. PsychCorp.

Kertesz, A., & Sheppard, A. (1981). The epidemiology of aphasic and cognitive impairment in stroke: Age, sex, aphasia type and laterality differences. Brain, 104(1), 117–128. 10.1093/brain/104.1.117

Kong, X.-Z., Mathias, S. R., Guadalupe, T., ENIGMA Laterality Working Group, Glahn, D. C., Franke, B., Crivello, F., Tzourio-Mazoyer, N., Fisher, S. E., Thompson, P. M., & Francks, C. (2018). Mapping cortical brain asymmetry in 17,141 healthy individuals worldwide via the ENIGMA Consortium. Proceedings of the National Academy of Sciences, 115(22), E5154–E5163. 10.1073/pnas.1718418115

Koo, T. K., & Li, M. Y. (2016). A guideline of selecting and reporting intraclass correlation coefficients for reliability research. Journal of Chiropractic Medicine, 15(2), 155–163. 10.1016/j.jcm.2016.02.012

Kurdi, M. Z. (2019). Measuring content complexity of technical texts: Machine learning experiments. In S. Isotani, E. Millán, A. Ogan, P. Hastings, & B. McLaren (Eds.), Artificial intelligence in education (Lecture Notes in Computer Science*, Vol.* 11626*, pp.* 148*–*152). Springer. 10.1007/978-3-030-23207-8_28

Kurdi, M. Z. (2020). Text complexity classification based on linguistic information: Application to intelligent tutoring of ESL. Journal of Data Mining & Digital Humanities, 2020, 1–40. 10.46298/jdmdh.6012

Kurdi, M. Z. (2024). Automatic diagnosis of Alzheimer’s disease using lexical features extracted from language samples. Journal of Medical Artificial Intelligence, 7. 10.21037/jmai-23-104

Lakens, D., Scheel, A. M., & Isager, P. M. (2018). Equivalence testing for psychological research: A tutorial. Advances in Methods and Practices in Psychological Science, 1(2), 259–269. 10.1177/2515245918770963

Lambon Ralph, M. A., Jefferies, E., Patterson, K., & Rogers, T. T. (2017). The neural and computational bases of semantic cognition. Nature Reviews Neuroscience, 18(1), 42–55. 10.1038/nrn.2016.150

Lanzi, A. M., Saylor, A. K., Fromm, D., Liu, H., MacWhinney, B., & Cohen, M. L. (2023). DementiaBank: Theoretical rationale, protocol, and illustrative analyses. American Journal of Speech-Language Pathology, 32(2), 426–438. 10.1044/2022_AJSLP-22-00281

Larrazabal, A. J., Nieto, N., Peterson, V., Milone, D. H., & Ferrante, E. (2020). Gender imbalance in medical imaging data sets produces biased classifiers for computer-aided diagnosis. Proceedings of the National Academy of Sciences, 117(23), 12592–12594. 10.1073/pnas.1919012117

Le, D., Licata, K., & Mower Provost, E. (2018). Automatic quantitative analysis of spontaneous aphasic speech. Speech Communication, 100, 1–12. 10.1016/j.specom.2018.04.001

le Cessie, S., & van Houwelingen, J. C. (1992). Ridge estimators in logistic regression. Journal of the Royal Statistical Society: Series C (Applied Statistics), 41(1), 191–201. 10.2307/2347628

Li, J., & Ji, L. (2005). Adjusting multiple testing in multilocus analyses using the eigenvalues of a correlation matrix. Heredity, 95(3), 221–227. 10.1038/sj.hdy.6800717

Li, T.-t., Zhang, P.-p., Zhang, M.-c., Zhang, H., Wang, H.-y., Yuan, Y., Wu, S.-l., Wang, X.-w., & Sun, Z.-g. (2024). Meta-analysis and systematic review of the relationship between sex and the risk or incidence of poststroke aphasia and its types. BMC Geriatrics, 24(1), 220. 10.1186/s12877-024-04765-0

Long, J. S., & Ervin, L. H. (2000). Using heteroscedasticity consistent standard errors in the linear regression model. The American Statistician, 54(3), 217–224. 10.1080/00031305.2000.10474549

Lundberg, S. M., & Lee, S.-I. (2017). A unified approach to interpreting model predictions. In Advances in Neural Information Processing Systems (Vol. 30, pp. 4765–4774).

MacWhinney, B. (2000). The CHILDES project: Tools for analyzing talk (3rd ed.). Lawrence Erlbaum Associates.

MacWhinney, B., Fromm, D., Forbes, M., & Holland, A. (2011). AphasiaBank: Methods for studying discourse. Aphasiology, 25(11), 1286–1307. 10.1080/02687038.2011.589893

Marquand, A. F., Rezek, I., Buitelaar, J., & Beckmann, C. F. (2016). Understanding heterogeneity in clinical cohorts using normative models: Beyond case-control studies. Biological Psychiatry, 80(7), 552–561. 10.1016/j.biopsych.2015.12.023

Mätzig, S., Druks, J., Masterson, J., & Vigliocco, G. (2009). Noun and verb differences in picture naming: Past studies and new evidence. Cortex, 45(6), 738–758. 10.1016/j.cortex.2008.10.003

McGlone, J. (1977). Sex differences in the cerebral organization of verbal functions in patients with unilateral brain lesions. Brain, 100(4), 775–793. 10.1093/brain/100.4.775

Miller, G. A. (1995). WordNet: A lexical database for English. Communications of the ACM, 38(11), 39–41. 10.1145/219717.219748

Mulac, A., Bradac, J. J., & Gibbons, P. (2001). Empirical support for the gender-as-culture hypothesis: An intercultural analysis of male/female language differences. Human Communication Research, 27(1), 121–152. 10.1111/j.1468-2958.2001.tb00778.x

Newman, M. L., Groom, C. J., Handelman, L. D., & Pennebaker, J. W. (2008). Gender differences in language use: An analysis of 14,000 text samples. Discourse Processes, 45(3), 211–236. 10.1080/01638530802073712

Nieuwenhuis, S., Forstmann, B. U., & Wagenmakers, E.-J. (2011). Erroneous analyses of interactions in neuroscience: A problem of significance. Nature Neuroscience, 14(9), 1105–1107. 10.1038/nn.2886

Ojala, M., & Garriga, G. C. (2010). Permutation tests for studying classifier performance. Journal of Machine Learning Research, 11, 1833–1863.

Pizzamiglio, L., Mammucari, A., & Razzano, C. (1985). Evidence for sex differences in brain organization in recovery in aphasia. Brain and Language, 25(2), 213–223. 10.1016/0093-934X(85)90081-1

Reimers, N., & Gurevych, I. (2019). Sentence-BERT: Sentence embeddings using Siamese BERT-networks. In Proceedings of the 2019 Conference on Empirical Methods in Natural Language Processing and the 9th International Joint Conference on Natural Language Processing (EMNLP-IJCNLP) (pp. 3982–3992). Association for Computational Linguistics. 10.18653/v1/D19-1410

Richardson, J. D., & Dalton, S. G. (2016). Main concepts for three different discourse tasks in a large non-clinical sample. Aphasiology, 30(1), 45–73. 10.1080/02687038.2015.1057891

Saffran, E. M., Berndt, R. S., & Schwartz, M. F. (1989). The quantitative analysis of agrammatic production: Procedure and data. Brain and Language, 37(3), 440–479. 10.1016/0093-934X(89)90030-8

Schuirmann, D. J. (1987). A comparison of the two one-sided tests procedure and the power approach for assessing the equivalence of average bioavailability. Journal of Pharmacokinetics and Biopharmaceutics, 15(6), 657–680. 10.1007/BF01068419

Scott, G. G., Keitel, A., Becirspahic, M., Yao, B., & Sereno, S. C. (2019). The Glasgow Norms: Ratings of 5,500 words on nine scales. Behavior Research Methods, 51(3), 1258–1270. 10.3758/s13428-018-1099-3

Shrout, P. E., & Fleiss, J. L. (1979). Intraclass correlations: Uses in assessing rater reliability. Psychological Bulletin, 86(2), 420–428. 10.1037/0033-2909.86.2.420

Sommer, I. E. C., Aleman, A., Bouma, A., & Kahn, R. S. (2004). Do women really have more bilateral language representation than men? A meta-analysis of functional imaging studies. Brain, 127(8), 1845–1852. 10.1093/brain/awh207

Song, K., Tan, X., Qin, T., Lu, J., & Liu, T.-Y. (2020). MPNet: Masked and permuted pre-training for language understanding. In Advances in Neural Information Processing Systems (Vol. 33, pp. 16857–16867).

Spearman, C. (1904). The proof and measurement of association between two things. The American Journal of Psychology, 15(1), 72–101. 10.2307/1412159

Stark, B. C. (2019). A comparison of three discourse elicitation methods in aphasia and age-matched adults: Implications for language assessment and outcome. American Journal of Speech-Language Pathology, 28(3), 1067–1083. 10.1044/2019_AJSLP-18-0265

Stark, B. C., Dutta, M., Murray, L. L., Bryant, L., Fromm, D., MacWhinney, B., Ramage, A. E., Roberts, A., den Ouden, D. B., Brock, K., McKinney-Bock, K., Paek, E. J., Harmon, T. G., Yoon, S. O., Themistocleous, C., Yoo, H., Aveni, K., Gutierrez, S., & Sharma, S. (2021). Standardizing assessment of spoken discourse in aphasia: A working group with deliverables. American Journal of Speech-Language Pathology, 30(1S), 491–502. 10.1044/2020_AJSLP-19-00093

Ullman, M. T. (2004). Contributions of memory circuits to language: The declarative/procedural model. Cognition, 92(*1–2*), 231–270. 10.1016/j.cognition.2003.10.008

Ullman, M. T., Miranda, R. A., & Travers, M. L. (2008). Sex differences in the neurocognition of language. In J. B. Becker, K. J. Berkley, N. Geary, E. Hampson, J. P. Herman, & E. A. Young (Eds.), Sex differences in the brain: From genes to behavior (pp. 291–309). Oxford University Press.

Wallentin, M. (2018). Sex differences in post-stroke aphasia rates are caused by age. A meta-analysis and database query. PLOS ONE, 13(12), e0209571. 10.1371/journal.pone.0209571

Wilmskoetter, J., Fridriksson, J., Gleichgerrcht, E., Stark, B. C., Delgaizo, J., Hickok, G., Vaden, K. I., Hillis, A. E., Rorden, C., & Bonilha, L. (2019). Neuroanatomical structures supporting lexical diversity, sophistication, and phonological word features during discourse. NeuroImage: Clinical, 24, 101961. 10.1016/j.nicl.2019.101961

Wirth, M., Horn, H., Koenig, T., Stein, M., Federspiel, A., Meier, B., Michel, C. M., & Strik, W. (2007). Sex differences in semantic processing: Event-related brain potentials distinguish between lower and higher order semantic analysis during word reading. Cerebral Cortex, 17(9), 1987–1997. 10.1093/cercor/bhl121

Xu, M., Liang, X., Ou, J., Li, H., Luo, Y.-J., & Tan, L. H. (2020). Sex differences in functional brain networks for language. Cerebral Cortex, 30(3), 1528–1537. 10.1093/cercor/bhz184

